# Neonatal eosinophils orchestrate intestinal barrier maturation and long-term immune homeostasis

**DOI:** 10.64898/2026.12.16.774521

**Authors:** Ignacio Gonzalez Perez, Daniel Crepaz, Kristina Handler, Glenn De Lange, Mathis Richter, Alessandra Gurtner, James King, Vitor H. Neves, Yinsheng Wang, Johanna M. Grimm, Sophia Heitele, Simone Santoro, Selma Aslani, Elsa Roussel, Mariana Moore, Burkhard Becher, Sarah Mundt, Melanie Greter, Christian Münz, Heping Xu, Emma Slack, Rossana C. N. Melo, Hassan Fazilaty, Ariel Munitz, Anne Müller, Oliver Soehnlein, Susanne M. Krug, Isabelle C. Arnold

**Affiliations:** Institute of Experimental Immunology, University of Zürich, Zürich, Switzerland; Institute of Experimental Pathology, Center for Molecular Biology of Inflammation (ZMBE), University of Münster, Münster, Germany; Laboratory of Cellular Biology, Department of Biology, Federal University of Juiz de Fora, Juiz de Fora, MG, Brazil; State Key Laboratory of Gene Expression, School of Medicine, School of Life Science, Westlake University, Hangzhou, Zhejiang, China; Westlake Laboratory of Life Sciences and Biomedicine, Hangzhou, Zhejiang, China; Institute of Food, Nutrition and Health, Department of Health Sciences and Technology, ETH Zürich, Zürich, Switzerland; Department of Neurology, University Hospital Zürich, University of Zürich, Zürich, Switzerland; Department of Clinical Microbiology and Immunology, Gray Faculty of Medical and Health Sciences, Tel Aviv University, Ramat Aviv, Tel Aviv, Israel; Institute of Molecular Cancer Research, University of Zürich, Zürich, Switzerland; Comprehensive Cancer Center Zürich, Zürich, Switzerland; Department of Gastroenterology and Hepatology, University Hospital Zürich, University of Zürich, Zürich, Switzerland; Clinical Physiology Nutritional Medicine, Division of Gastroenterology, Infectiology and Rheumatology, Charité - Universitätsmedizin Berlin, Berlin, Germany; Botnar Institute of Immune Engineering, Allschwil, Switzerland; Department of Immunology and Immunotherapy, Icahn School of Medicine at Mount Sinai, New York, USA; Cancer Macroenvironment Lab, The Francis Crick Institute, London, UK

## Abstract

Eosinophils populate the gastrointestinal tract before birth, but their contribution to postnatal maturation and microbial colonisation remains poorly defined. Here, we identify a preweaning wave of specialised eosinophils in mice, with shared features in human cord blood. Neonatal eosinophils displayed a stable developmental program combining reduced cytotoxicity with enhanced tissue-remodelling gene expression. They preferentially accumulated near colonic crypts and supported barrier maturation, tight junction architecture and epithelial-stromal organisation. Eosinophil-derived TGF-β1 promoted epithelial proliferation and altered stromal niche-factor expression. Mitochondrial redox regulation supported antibacterial activity and influenced selected microbial taxa. Transient neonatal depletion caused persistent microbial and mucosal immune alterations despite eosinophil recovery, and enhanced adult eosinophilic airway responses and diet-induced hepatic steatosis. These findings reveal the complementary developmental and antimicrobial functions of neonatal eosinophils, highlighting how immune cells acting during early life support intestinal homeostasis and influence later responses to environmental challenges.

## Background

The neonatal period is critical for intestinal and immune development, during which microbial colonisation, barrier maturation and immune education shape long-term homeostasis and disease susceptibility^1^. In mice, the pre-weaning phase is characterised by rapid crypt morphogenesis, establishment of a proliferative stem cell niche and initiation of lineage-specific epithelial differentiation, together with progressive tightening of the epithelial barrier through upregulation of tight junction proteins^2^,^3^. Stromal-epithelial crosstalk within the pericryptal niche is coordinated by opposing Wnt and Bone Morphogenetic Protein (BMP) signalling gradients, which drive epithelial proliferation, patterning and maturation^4^,^5^. In parallel, early-life microbial colonisation plays a central role in immune education and in determining the adult microbiota composition^6−8^. Disruptions in host-commensal interactions during this “window of opportunity” can result in persistent dysbiosis and increase the risk of immune-mediated diseases later in life, such as inflammatory bowel disease, allergies and asthma^9^,^10^.

Eosinophils are bone marrow-derived granulocytes that arise from lineage-committed progenitors. In healthy tissues, small numbers of eosinophils are present in the lungs, thymus, adipose tissue, uterus and mammary glands^11^. The largest population of tissue-resident eosinophils is located in the gastrointestinal (GI) lamina propria in both mice and humans, where they account for 5-25% of the total leukocytes^12^. Beyond their classical roles in type 2 inflammation, eosinophils are increasingly recognised as highly plastic cells with important homeostatic functions within the GI tract including tissue remodelling, immune regulation and host defence^13−18^.

Eosinophils are recruited to the GI tract during foetal development and remain stably present throughout life^19^. This contrasts with the murine lung, where eosinophils are absent at birth but accumulate during the first week of life^20^. These observations suggest that eosinophils may play a key role in early postnatal intestinal development, however, their contribution to the establishment of the epithelial barrier and the shaping of initial microbial communities remains largely unknown.

Here, we investigated the function of neonatal eosinophils in the murine colon and their impact on epithelial barrier maturation, immune homeostasis and microbiota composition. We found that the eosinophil lineage undergoes systemic expansion during postnatal development, leading to their transient accumulation in the GI tract. These neonatal eosinophils were highly activated, displayed enhanced secretory activity but reduced cytotoxicity, and followed a fixed tissue remodelling developmental program with limited plasticity that was imprinted in the bone marrow. Within the neonatal colon, eosinophils preferentially localised to pericryptal niches where they orchestrated stromal-epithelial crosstalk and barrier maturation via interleukin (IL)-1β and transforming growth factor (TGF)-β signalling. They further regulated the founder microbiota in part through mitochondrial reactive oxygen species (ROS), and their constitutive loss or transient depletion during postnatal life resulted in microbial imbalance, long-lasting immune dysregulation and greater susceptibility to allergic and metabolic diseases in adulthood.

## Results

### A postnatal wave of phenotypically distinct eosinophils accumulates in the developing colon

To define the developmental dynamics of eosinophils, we quantified their frequencies in the murine bone marrow (BM), blood and colon (CO) from birth to adulthood by flow cytometry. Eosinophils were already present at birth^19^, but their frequencies increased during the preweaning period, with sequential peaks in the BM at postnatal days 4-14 (P4-P14), blood at P14, and colon at P14-P21 (**Figures 1A-C and S1A, S1B**). Enrichment was most pronounced in the proximal colon segment (**Figures 1D and S1C**) and coincided with elevated expression of *Ccl11, Il33* and *Il5* in the lamina propria before weaning (**Figures 1E and S1D, S1E**). Postnatal enrichment was observed in both C57BL/6 and BALB/c mice (**Figure S1F**). We therefore selected P14 for subsequent analyses, when peak eosinophil frequencies in the BM and blood coincide with the onset of maximal colonic enrichment, allowing us to examine eosinophil phenotypes across compartments at a shared developmental stage.

**Figure 1:**
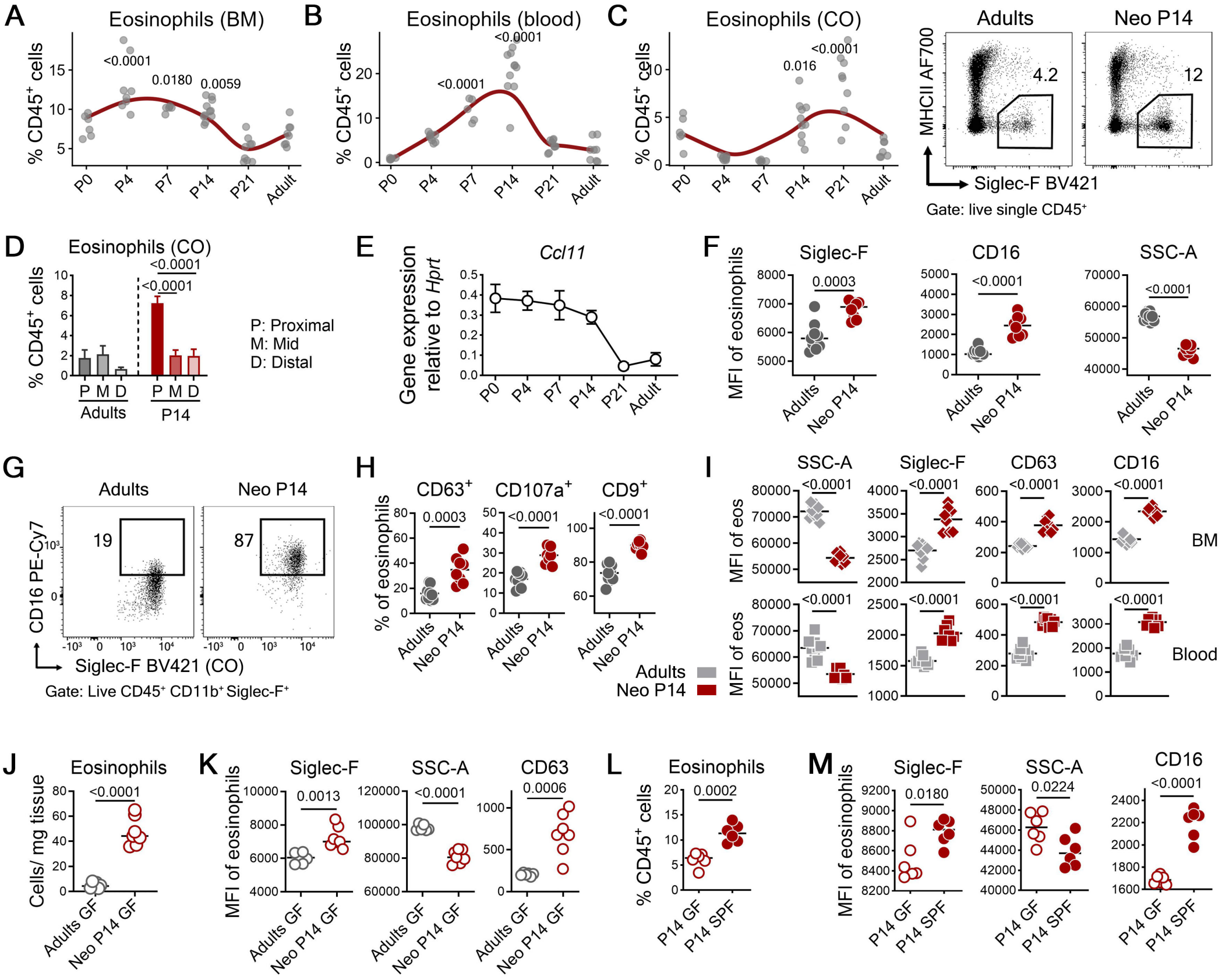
A postnatal wave of phenotypically distinct eosinophils accumulates in the developing colon. (A-C) Frequency of eosinophils among live CD45^+^ leukocytes in the bone marrow (BM) (A), blood (B) and colon (CO) (C) of naïve B6 mice at the indicated timepoints after birth and in 8 weeks-old (adults), as determined by flow cytometry. Eosinophils were gated as live CD45^+^ CD11b^+^ MHCII^−^ Ly6G^−^ Siglec-F^+^ cells. Each dot represents one mouse (n=5 to 10 mice per timepoint). (C, right) Representative flow cytometry plots of colonic eosinophils from 8 weeks-old (adults) and postnatal day 14 (P14) mice. Numbers indicate the percentage of cells within the gate. (D) Frequency of eosinophils among live CD45^+^ cells in the proximal (P), mid (M) and distal (D) CO of adult and P14 mice (n=3 per group). (E) Expression of *Ccl11* normalised to *Hprt* in whole CO tissue of B6 mice at the indicated timepoints after birth (n=5-13 per group). (F-I) Eosinophils were analysed in adult and P14 mice by flow cytometry (n=8 per group). (F) Mean fluorescence intensity (MFI) of Siglec-F, CD16 and side scatter (SSC-A) of CO eosinophils. (G) Representative flow cytometry plots of FcγRIII/CD16 and Siglec-F expression on CO eosinophils, gated on live CD45^+^ CD11b^+^ Siglec-F^+^ cells. (H) Frequency of secretory markers (CD63^+^, CD107a^+^ and CD9^+^) cells among CO eosinophils. (I) MFI of SSC-A, Siglec-F, CD63 and CD16 of BM (top) and blood (bottom) eosinophils. (J) Eosinophil counts per mg CO tissue in germ free (GF) adult and P14 mice (n=6-7 per group). (K) MFI of Siglec-F, SSC-A and CD63 of CO eosinophils from GF adult and P14 mice (n=6-7 per group). (L) Frequency of eosinophils among live CD45^+^ cells in the CO of GF and specific pathogen free (SPF) P14 mice (n=6 per group). (M) MFI of Siglec-F, SSC-A and CD16 of colonic eosinophils from GF and SPF P14 mice (n=6 per group). Data are presented as medians (F, G, I-N) and as mean ± SEM (D, E). Lines in (A, B and C) represent a locally weighted regression (LOESS) fit through individual data points. Statistical analysis: one-way ANOVA followed by Dunnett’s multiple comparisons test against the adult group (A, B and C); p values indicate the comparison of each timepoint to adults. (D) and two-tailed unpaired Student’s t-test (F, G, I-N). (A-J). Data are representative of two-three independent experiments.

Beyond their increased abundance, P14 eosinophils exhibited a markedly distinct phenotype compared with their adult counterparts (8-week-old mice), characterised by higher Siglec-F and FcγRIII (CD16) expression and reduced granularity, as assessed by side scatter (SSC-A) (**Figures 1F, 1G and S1G, S1H**). They also expressed elevated levels of the degranulation-associated markers CD63, CD9 and CD107a, consistent with enhanced secretory activity (**Figures 1H and S1I**). By contrast, the intestinal activation markers CD80 and PD-L1^18^ were elevated at birth but declined during the first postnatal week (**Figure S1J**). Notably, the P14 phenotype was also evident in BM and blood eosinophils (**Figure 1I**), suggesting that it is established before colonic entry. Germ-free (GF) mice likewise exhibited colonic eosinophil enrichment and a distinct neonatal phenotype at P14 relative to adult GF mice (**Figures 1J, 1K**). However, compared with age-matched specific-pathogen-free (SPF) mice, GF neonates tended to have fewer colonic eosinophils and displayed lower Siglec-F and CD16 expression and greater granularity (**Figures 1L, 1M and S1K**). Thus, microbial colonisation is dispensable for the emergence of the neonatal eosinophil phenotype but modulates the extent to which its features are expressed.

### Neonatal eosinophils retain a distinct developmental program associated with reduced cytotoxicity

The conserved phenotypic characteristics of P14 eosinophils across the BM, blood and colon prompted us to investigate whether they reflect a distinct developmental program established during eosinophil differentiation. We performed single-cell RNA sequencing (scRNA-seq) on eosinophils isolated from the BM, blood and colon of P14 *Il5*-tg mice, which have elevated eosinophil numbers across tissues^21^, using our established protocol^22^. We integrated these profiles with previously generated adult *Il5*-tg eosinophil datasets^18^ and used Slingshot to infer a pseudotime trajectory spanning BM, blood and colon (**Figures 2A and S2A, S2B**). Along this trajectory, P14 eosinophils showed increased expression of genes associated with metabolism, extracellular matrix (ECM) remodelling (*Col3a1, Col1a1, Mmp8*), and secretory activity (*Cd63*) relative to adult eosinophils (**Figure 2B**). Genes encoding the antimicrobial calprotectin subunits *S100a8* and *S100a9* were upregulated, whereas those encoding eosinophil granule proteins (*Prg2, Epx, Ear1, Ear2, Ear6*) were downregulated, indicating reduced granule protein synthesis (**Figures 2C and S2C**). Reduced expression of granulogenesis-associated genes was already detectable at the multipotent progenitor (MPP) and granulocyte-monocyte progenitor (GMP) stages in P14 BM (**Figures S2D, S2E**), suggesting that features of the neonatal eosinophil program emerge early during haematopoietic differentiation.

**Figure 2:**
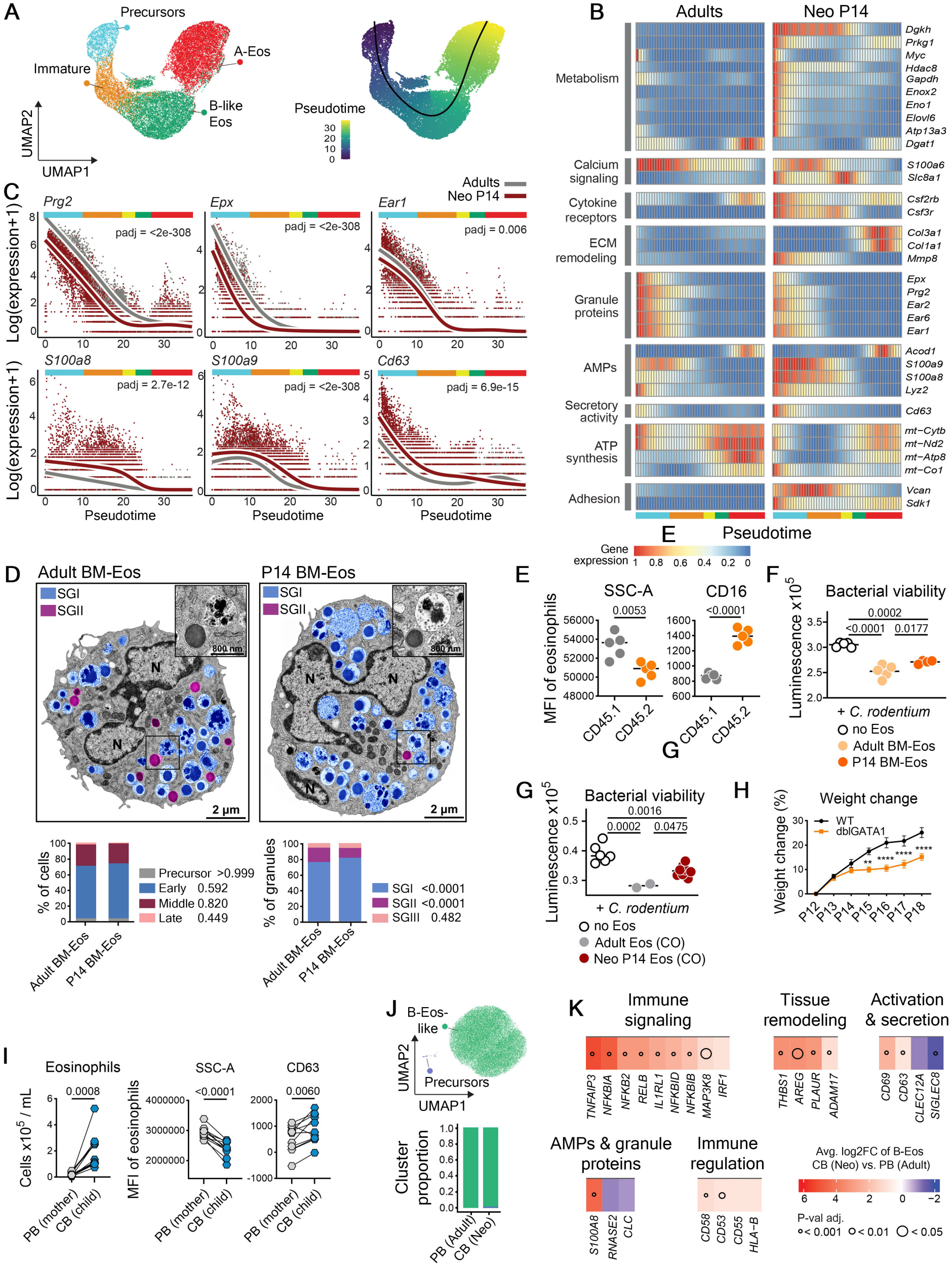
Neonatal eosinophils retain a distinct developmental program associated with reduced cytotoxicity. (A–C) *Il5*-transgenic (*Il5*-tg) mice (adults *n* = 3, P14 *n* = 6). (A) Uniform Manifold Approximation and Projection (UMAP) of combined adult and postnatal day 14 (P14) eosinophils from bone marrow (BM), blood, colon (CO), and small intestine (SI). Colours indicate eosinophil subtypes (left) and pseudotime of the inferred cellular trajectory (right). (B) Heatmap of significantly differentially expressed genes (DEGs) between adult and P14 eosinophils along the pseudotime trajectory, sorted into blocks of functional properties. (C) Selected DEGs between adult and P14 eosinophils along the pseudotime trajectory, sorted into blocks of functional properties. (C) Selected DEGs between adult and P14 eosinophils along pseudotime shown with line plots. The y-axis represents the log-transformed gene expression + 1 to account for zero counts. (D) Representative transmission electron microscopy (TEM) images of bone marrow-derived eosinophils (BM-Eos) from adult and P14 mice, with immature specific granules type I (SGI, blue) and intermediate specific granules type II (SGII, magenta) pseudocoloured. Insets show magnified granules. N: nucleus. Scale bars: 2 µm and 800 nm (insets). Bottom: frequency of precursor cells and early, middle, and late eosinophils (left), and frequency of SGI, SGII, and late crystallized specific granules (SGIII) among total granules (right). *n* = 200 cells per group from *n* = 3 adults and *n* = 7 P14 mice. (E) MFI of side scatter (SSC-A) and CD16 of colonic eosinophils in CD45.1 adult recipient mice 72 hours after adoptive transfer of CD45.2 P14 BM-Eos, comparing endogenous (CD45.1) and transferred (CD45.2) eosinophils (*n* = 5 per group). (F) *C. rodentium* (ICC180) viability, measured by luminescence, after exposure to adult or P14 BM-Eos or without eosinophils (no Eos) (Eos *n* = 2 × 10^5^; adults *n* = 5, P14 *n* = 4). (G) *C. rodentium* (ICC180) viability after exposure to FACS-sorted colonic eosinophils from adult or P14 mice or without eosinophils (Eos *n* = 2 × 10^5^; adults *n* = 2, P14 *n* = 8). (H) Body weight change of wild-type (WT) and eosinophil-deficient dblGATA1 mice on a C57BL/6 background, orally infected with *C. rodentium* at postnatal day 12 (P12) and monitored until P18, expressed relative to the weight at infection (*n* = 6 per group). (I) Eosinophil counts per mL (left) and MFI of SSC-A and CD63 (right) of human eosinophils from paired maternal peripheral blood (PB) and neonatal cord blood (CB) (*n* = 11 pairs). (J) UMAP (top) and barplot of cluster proportions (bottom) of integrated and annotated PB and CB eosinophils. (K) Heatmap showing the average log2-fold change (avg. log2FC) between CB and PB within basal-like eosinophils (B-Eos-like). Genes are grouped by functional properties. Dot size indicates the adjusted *p* value (PB *n* = 5 and CB *n* = 4). Data are presented as medians (E–G), as individual paired values (I), and as mean ± SEM (H). (B, C) Colour bar indicates eosinophil subtypes ordered along the trajectory [blue: precursors, orange: immature, yellow: circulating, green: B-Eos (basal), red: A-Eos (active)]. (J, K) *n* = 7 PB and 7 CB. Statistical analysis: Wald test and FDR (false discovery rate) correction of *p* values (*p*adj) (B, C), two-tailed Fisher’s exact test (D), two-tailed unpaired Student’s *t*-test (E), one-way ANOVA (F, G) with Tukey’s *post hoc* test, two-way ANOVA with Šídák’s multiple comparisons test (H), paired *t*-test (I), and Wald test (negative binomial GLM) with Benjamini–Hochberg correction of *p* values from pseudobulks (K). **, *p* < 0.01; ****, *p* < 0.0001.

To investigate whether this program is cell intrinsic, we differentiated eosinophils from unfractionated P14 and adult BM cells under identical culture conditions for 14 days^23^. Intriguingly, eosinophils derived from neonatal BM (P14 BM-Eos) retained their characteristic phenotype upon in vitro differentiation (**Figure S2F**). Transmission electron microscopy revealed comparable distributions of precursor cells and early, intermediate and late eosinophil developmental stages in neonatal and adult cultures. Despite these similar maturation-stage distributions, P14 BM-Eos contained a higher proportion of immature type I specific granules (SGI) and a lower proportion of intermediate SGII granules, whereas mature SGIII granules were comparable (**Figures 2D and S2G**). Bulk RNA sequencing further confirmed the retention of neonatal transcriptional features, including lower expression of granule-protein genes (*Epx, Ear2, Prg2*) and higher expression of tissue-remodelling enzymes (*Mmp8, Adam19*), antimicrobial effectors (*Camp, S100a8*) and activation-associated markers (*Cd101, Cd274*) (**Figure S2H**).

To further evaluate the plasticity of P14 BM-derived eosinophils, we adoptively transferred them into adult CD45.1 recipient mice. Three days post-transfer, P14 BM-derived eosinophils (CD45.2) that had migrated to the colon continued to exhibit elevated CD16 expression and reduced granularity relative to the endogenous host eosinophils (**Figure 2E**), suggesting a limited capacity for postnatal reprogramming by external cues.

Given the contribution of eosinophil granule proteins to antibacterial defence against *Citrobacter rodentium*^15^, we next examined whether the neonatal program was associated with altered bactericidal activity. P14 BM-Eos killed *C. rodentium* less efficiently *in vitro* than adult BM-Eos (**Figure 2F**), and the same difference was evident in eosinophils freshly isolated from the intestinal lamina propria of P14 and adult *Il5*-tg mice (**Figure 2G**), suggesting neonatal eosinophils contribute to the host response to infection in ways not explained by their local bactericidal activity alone. Following infection at P12, eosinophil-deficient ΔdblGATA mice had lower faecal bacterial burdens at P18 and no detectable differences in major colonic immune populations (**Figure S2I**). However, they gained less weight than WT littermates (**Figure 2H**), suggesting that neonatal eosinophils contribute to the host response to infection through functions not explained by bacterial burden alone.

To determine whether these neonatal features are conserved in humans, we compared eosinophils from matched maternal peripheral blood (PB) and newborn cord blood (CB). CB eosinophils were more abundant and displayed lower granularity and higher surface CD63, together with reduced expression of several adhesion molecules and chemokine receptors (**Figures 2I and S2J, S2K**). Comparisons with PB eosinophils from non-pregnant control adults confirmed these differences (**Figure S2L**). scRNA-seq profiling showed that human circulating eosinophils predominantly resembled the basal eosinophil state previously defined in mice^18^ (B-Eos-like), with CB samples additionally enriched for a small precursor population (**Figure 2J**). Relative to adult eosinophils, CB eosinophils showed increased expression of genes associated with NF-κB and MAPK signalling, tissue remodelling (*THBS1, PLAUR*), activation (*CD69*), secretion (*CD63*), and antimicrobial responses (*S100A8*), alongside reduced expression of granule-associated genes (*RNASE2, CLC*) (**Figure 2K**).

Together, these findings identify shared features of neonatal eosinophil differentiation in mice and humans, linking reduced granule-associated gene expression to a distinct activation and tissue-remodelling programme.

### Neonatal colonic eosinophils occupy distinct spatial niches and express tissue-remodelling programmes

To gain further insight into the functional specialisation of neonatal eosinophils within the GI tract, we first examined their localisation by eosinophil peroxidase (EPX)/Siglec-F immunofluorescence. Unlike in adult tissue, low granule-protein expression and high background staining precluded reliable quantification of eosinophil density at P14. Nevertheless, the staining revealed an age-dependent difference in localisation, with neonatal eosinophils concentrated near the crypt bases and submucosa, whereas adult eosinophils predominantly occupied more superficial regions of the mucosa (**Figures 3A and S3A, S3B**).

**Figure 3:**
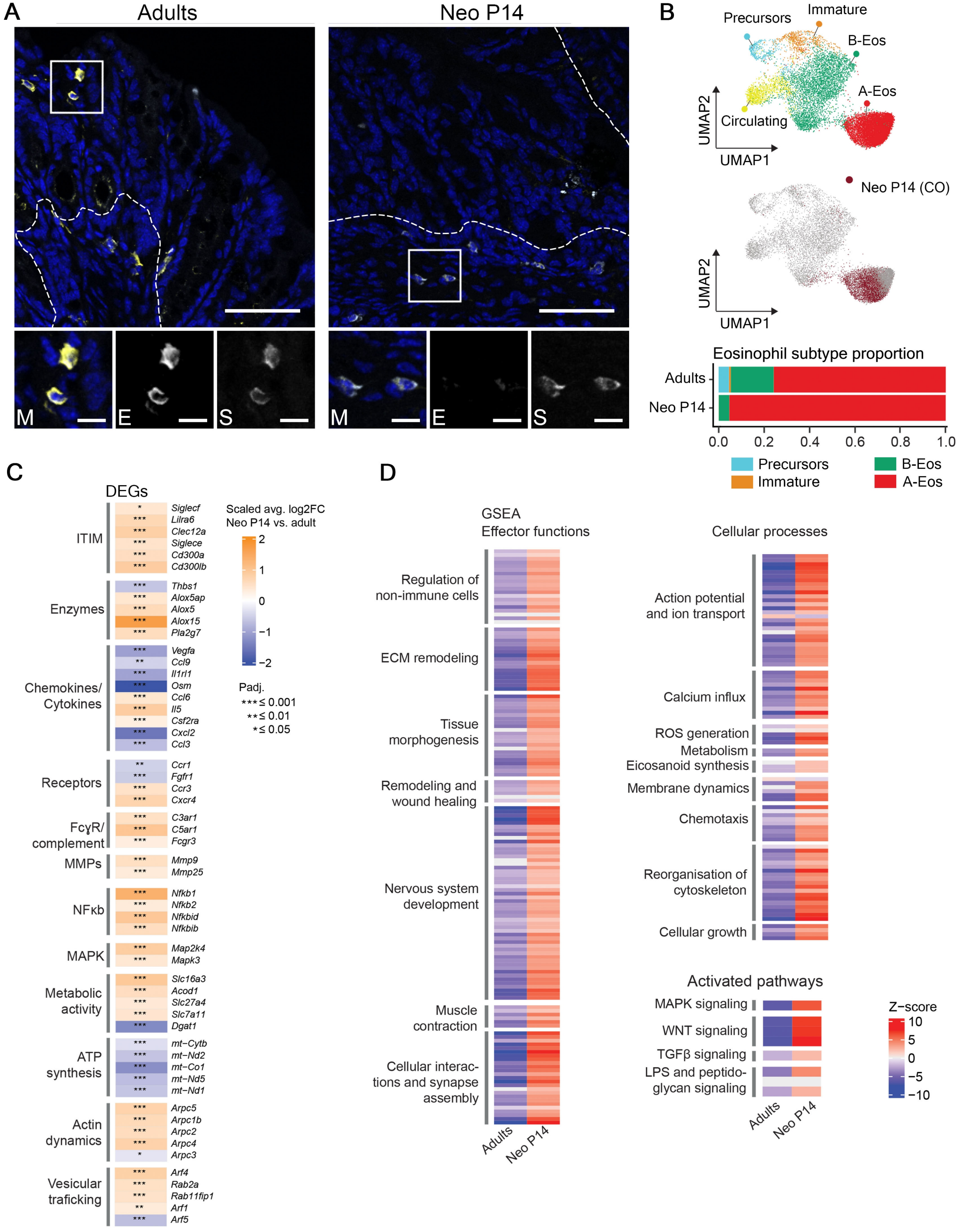
Neonatal colonic eosinophils occupy distinct spatial niches and express tissue-remodelling programmes. (A) Representative confocal laser scanning images of mid-colon from 8-week-old (adult) and postnatal day 14 (P14) mice. Dashed lines indicate the crypt base. Insets show the merged overlay (M) and individual greyscale channels for EPX (E) and Siglec-F (S). DAPI shows cell nuclei (blue). Scale bars: 25 µm and 10 µm (insets). Representative of two independent experiments. (B–D) *Il5*-transgenic (*Il5*-tg) mice (adults n = pool of 3, P14 n = pool of 6). (B) Uniform Manifold Approximation and Projection (UMAP) of integrated eosinophil single-cell transcriptomes from adult bone marrow (BM), blood, spleen (SPL), stomach (STO), colon (CO) and small intestine (SI) and from P14 CO and SI, coloured by eosinophil subtype (top) and with P14 CO eosinophils highlighted (middle). Barplot of eosinophil subtype proportions among adult and P14 CO eosinophils (bottom); circulating eosinophils were not detected in the CO. (C) Heatmap showing the scaled average log2 fold change (P14 over adult) of selected significantly differentially expressed genes (DEGs) between adult and P14 colonic eosinophils. Genes are arranged into functional groups. Asterisks indicate the adjusted p value. (D) Heatmap of selected gene sets from gene set enrichment analysis (GSEA) significantly enriched in P14 colonic eosinophils, arranged into effector functions, cellular processes and activated pathways. Enrichment is shown by z-score. Statistical analysis: non-parametric Wilcoxon rank sum test with Bonferroni correction of p values (C) and variance-inflated Wilcoxon rank sum test with Bonferroni correction of p values (D).

We next compared the transcriptional profiles of neonatal and adult colonic eosinophils using our integrated scRNA-seq dataset. P14 eosinophils showed a significant enrichment in the A-Eos cluster compared with adult eosinophils (**Figures 3B and S3C–S3H**). Differential gene expression (DEGs), gene set enrichment analysis (GSEA), and regulon analysis (SCENIC) ^24^,^25^ identified distinct neonatal programmes (**Figures 3C, 3D and S3I**). Neonatal eosinophils also showed increased expression of genes associated with NF-κB and MAPK signalling, matrix remodelling (*Mmp9, Mmp25, Adam8*), and lipid mediator synthesis (*Alox5, Alox15*), together with enrichment of gene sets related to tissue morphogenesis and regulation of non-immune cells. Additional transcriptional features included increased expression of genes involved in vesicular trafficking and actin dynamics, alongside enrichment of pathways associated with FcγR-mediated phagocytosis, calcium signalling, ion transport, and ROS generation. Despite only moderate overlap in the total genes detected across datasets, most genes differentially expressed between P14 and adult eosinophils in *Il5*-tg mice were also differentially expressed in an independent wild-type dataset (**Figures S3J and S3K**), supporting the relevance of these neonatal transcriptional features beyond IL-5 overexpression. P14 colonic eosinophils from *Il5*-tg and WT mice also displayed broadly similar phenotypes (**Figure S3L**).

Together, these findings identify a spatially and transcriptionally distinct neonatal eosinophil state, consistent with a role in remodelling the developing intestinal niche.

### Neonatal eosinophils support intestinal barrier maturation and tight junction organisation

The distinct localisation and tissue-remodelling programmes of neonatal eosinophils prompted us to investigate whether they contribute to intestinal barrier maturation. Since postnatal barrier development involves a progressive decline in macromolecular permeability^26^, we measured serum fluorescence following oral FITC-dextran (40 kDa) administration in WT and eosinophil-deficient PHIL^27^ littermates at P7 and P14. PHIL mice showed increased serum fluorescence at P7 but not P14 (**Figure 4A**), indicating an early permeability defect that was no longer detectable at P14.

**Figure 4:**
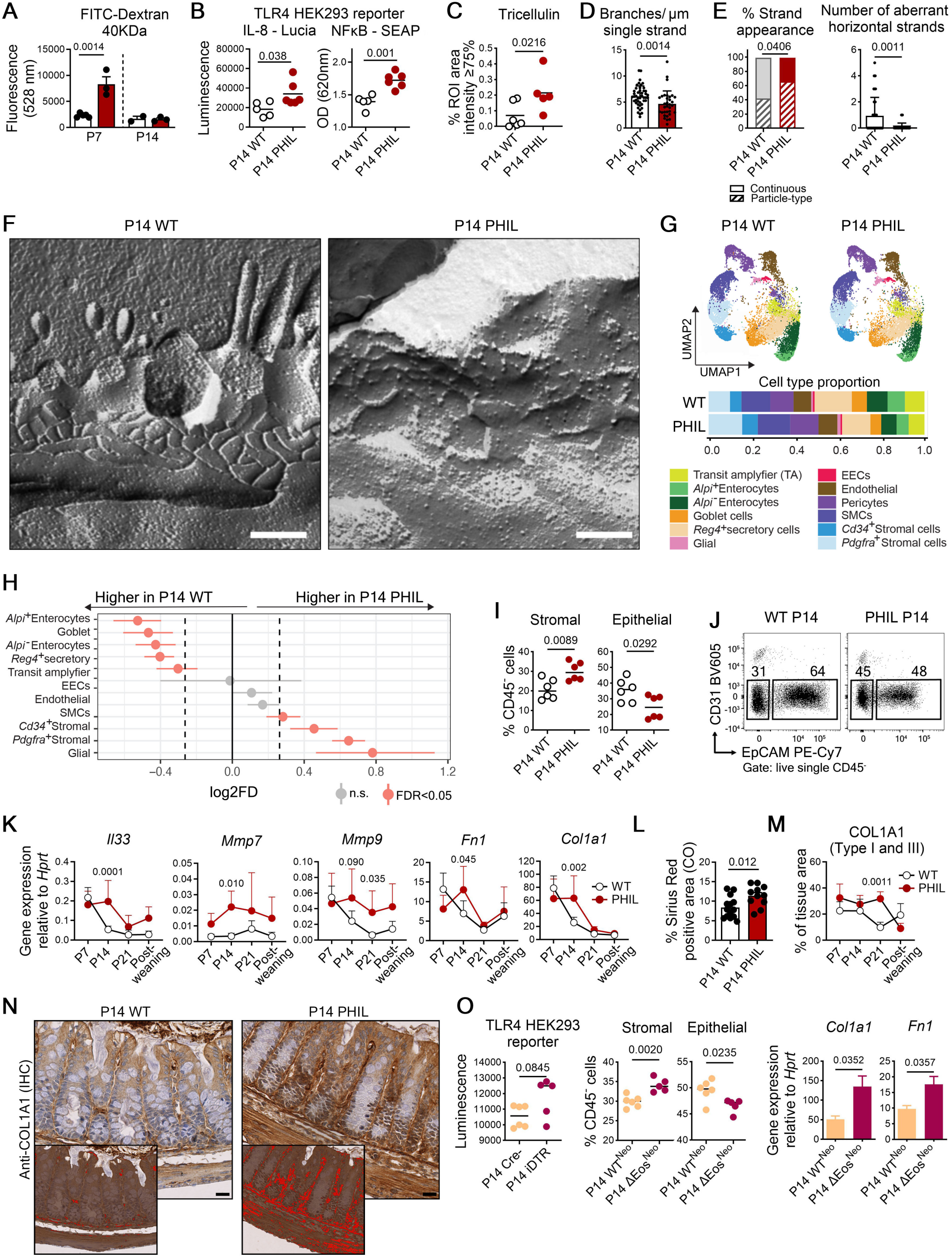
Neonatal eosinophils support intestinal barrier maturation and tight junction organization. (A) Intestinal permeability to FITC-dextran (40 kDa) after oral gavage, quantified by serum fluorescence (528 nm), in wild type (WT) and eosinophil-deficient (PHIL) littermates at postnatal day 7 (P7) and P14 (n=2-5 per group). (B) HEK-Blue-Lucia™ mTLR4 reporter cells (NF-κB/IL-8) stimulated for 24 h with serum from P14 WT or PHIL mice. IL-8 pathway activation was quantified by luciferase activity in the supernatant using QUANTI-Luc™ (left), and NF-κB-induced secreted embryonic alkaline phosphatase (SEAP) activity by optical density (OD) at 620 nm using QUANTI-Blue™ (right) (WT n=5, PHIL n=6). (C) Quantification of tricellulin immunofluorescence in P14 WT and PHIL colon (CO), shown as the percentage of region of interest (ROI) area with signal intensity ≥75% of maximum intensity. Each symbol represents one mouse (mean of 2 to 10 ROIs per mouse; WT n=6, PHIL n=5). (D-F) Freeze-fracture electron microscopy (FFEM) of bicellular tight junctions (bTJ) in colonic epithelium from P14 WT and PHIL mice. Each symbol represents one analysed TJ network (WT n=49, PHIL n=33 images from 6 mice per group. (D) Number of branching points per μm of horizontally oriented strand length. (E) Proportion of TJ networks with predominantly continuous or particle-type strand appearance (left), and number of aberrant horizontal strands per TJ network (right). (F) Representative FFEM images of colonic TJ strand networks from P14 WT and PHIL mice. Scale bars: 200 nm. (G) UMAP of CD45-negative cells from the CO of P14 WT and PHIL littermates (top), and barplot of cell type proportions (bottom). TA: transit amplifying, EECs: enteroendocrine cells, SMCs: smooth muscle cells. (H) Point-range plot comparing cell type proportions between P14 WT and PHIL CO CD45-negative cells, shown as log2 fold difference (log2FD). (G, H) WT n=4, PHIL n=4. (I) Frequency of stromal (CD31^−^ EpCAM^−^) and epithelial (EpCAM^+^) cells among live CD45^−^ CD31^−^ CO cells in P14 WT and PHIL mice (n=6 per group). (J) Representative flow cytometry plots of CD31 and EpCAM expression on CO cells from P14 WT and PHIL mice, gated on live single CD45^−^ cells. Numbers indicate the percentage of cells within each gate. (K) Expression of *Il33, Mmp7, Mmp9, Fn1* and *Col1a1* normalised to *Hprt* in whole CO tissue from WT and PHIL mice at the indicated timepoints (n=5-13 per group). (L) Percentage of Sirius red-positive area in CO sections from P14 WT and PHIL mice (WT n=12, PHIL n=11). (M) Percentage of tissue area positive for COL1A1 by immunohistochemistry (IHC) in WT and PHIL CO at the indicated timepoints (n=5-9 per group). (N) Representative anti-COL1A1 IHC images of P14 WT and PHIL CO. Insets show the positive area detected by the trained pixel classifier (red). Scale bars: 20 μm. (O) P14 mice in which eosinophils were depleted by diphtheria toxin at P5, P7 and P10 (ΔEos^Neo^, Epx-Cre^+^ × iDTR) compared with Cre-negative littermates (WT^Neo^): TLR4 reporter activation by serum (left), frequency of stromal and epithelial cells among CD45^−^ CO cells (middle), and expression of *Col1a1* and *Fn1* normalised to *Hprt* in whole CO tissue (right) (WT^Neo^ n=6, ΔEos^Neo^ n=6). Data are presented as medians (B, C, I, O left and middle), as mean ± SEM (A, D, K, L, M, O right) and as percentage of TJ networks (E left). Statistical analysis: two-tailed unpaired Student’s t-test (A, B, C, I, L, O); for FFEM, Welch’s t-test or two-tailed Mann-Whitney U test depending on normality (Shapiro-Wilk) with Holm correction for multiple comparisons (D, E right) and Fisher’s exact or χ^2^ test (E left); permutation test with Benjamini-Hochberg (FDR) adjusted p values (H); multiple unpaired t-tests with correction (K, M). (I, O) Data are representative of two independent experiments.

To assess whether eosinophil deficiency was also associated with increased systemic exposure to microbial products, we measured serum TLR4-stimulatory activity at P14. Serum from P14 PHIL mice elicited greater activation of TLR4-expressing HEK293 reporter cells than WT serum, as measured by SEAP and IL-8 promoter-driven luciferase activity (**Figure 4B**). This difference was no longer detected in adult mice (**Figure S4A**).

To examine potential junctional changes associated with these findings, we measured tight junction protein levels in P14 colonic tissue by western blot. PHIL mice showed increased levels of tricellulin (TRIC), a major determinant of the paracellular barrier to macromolecules at tricellular tight junctions (tTJs)^28^, whereas the other junctional proteins examined showed no detectable differences (**Figures S4B, S4C**). Immunofluorescence staining further revealed increased TRIC intensity at tTJs in PHIL colonic epithelium (**Figures 4C and S4D**), compatible with compensatory junctional remodelling.

We next examined tight junction ultrastructure by freeze-fracture electron microscopy (FFEM) at P14. Tricellular junctions were encountered infrequently in fracture replicas, thus limiting quantitative comparison. Nevertheless, analysis of the bicellular tight junction (bTJ) network revealed selective differences in strand organisation. PHIL mice exhibited fewer branching points than WT mice, whereas horizontal strand number, meshwork depth and strand density did not differ significantly (**Figures 4D and S4E**). Networks with a predominantly particle-type appearance were more common in PHIL mice, while strands classified as aberrant were less frequent (**Figures 4E, 4F**). These findings indicate altered bTJs organisation despite comparable strand number and density.

To characterise tissue composition at this stage, we profiled CD45-negative colonic cells from P14 WT and PHIL mice by scRNA-seq (**Figures 4G and S4F**). Eosinophil deficiency was associated with reduced representation of epithelial populations, including absorptive epithelial cells, goblet cells, Reg4^+^ secretory cells and transit-amplifying (TA) cells, together with increased representation of stromal, smooth muscle and glial cells (**Figure 4H**).

Flow cytometry confirmed an increased stromal-to-epithelial cell ratio at P14, which was normalised at adulthood (**Figures 4I, 4J and S4G, S4H**). Transcriptional analysis identified changes in epithelial and fibroblast programs related to cell-cell adhesion, epithelial differentiation and barrier function, including reduced expression of *Cldn4, Cldn7* and *Cdh17* (**Figures S4I, S4J**).

These transcriptional changes were paralleled by increased tissue expression of *Il33*, matrix-remodelling enzymes (*Mmp7, Mmp8, Mmp9, Mmp25*) and ECM components (*Col1a1, Fn1*) (**Figures 4K and S4K**). Histological analysis further revealed increased deposition of type I and III collagen (**Figures 4L–4N**), supporting remodelling of the colonic extracellular matrix (ECM). Myeloid profiling provided additional evidence of an altered tissue environment, with increased representation of monocytes/macrophages and neutrophils (not shown), a lower proportion of mature macrophages and induction of pro-inflammatory (*Trem1, Il1b, Csf2rb, Cxcl2, Tnfaip2*) and microbial-recognition transcriptional programs in monocytes and macrophages (**Figure S4L**). The selective depletion of eosinophils by diphtheria toxin (DT) administration in *Epx*-Cre^+^ x iDTR^fl/fl^ (ΔEos^Neo^) mice beginning at P5 recapitulated most of the epithelial abnormalities observed in PHIL mice at P14 (**Figure 4O**).

Taken together, these findings associate neonatal eosinophil deficiency with an early permeability defect, altered junctional architecture and epithelial-stromal reorganisation, with ECM remodelling and myeloid activation potentially reflecting a compensatory response to barrier dysfunction.

### Eosinophil-derived TGF-β1 supports epithelial proliferation and stromal-epithelial communication

To better characterise how eosinophil deficiency might affect colonic maturation, we examined epithelial proliferation and stromal signalling in WT and PHIL neonates. Flow cytometry revealed a lower frequency of Ki-67^+^ epithelial cells in PHIL mice at P7 and P14 (**Figure 5A**). At P14, PHIL mice also showed reduced representation of SCA-1^lo^ CD24^lo^ CD44^hi^ epithelial cells at P14 (**Figure 5B**), consistent with a smaller progenitor-like fraction. The proportion of Ki-67^+^ cells within this population was comparable between genotypes (**Figure 5C**), indicating that its reduced representation was not accompanied by a detectable change in its cycling fraction. Postnatal eosinophil depletion in ΔEos^Neo^ mice reproduced both the lower epithelial Ki-67^+^ frequency and the smaller progenitor-like fraction (**Figure 5D**), indicating that these changes could arise following eosinophil loss after birth. These deficits were no longer evident in adult PHIL or ΔEos^Neo^ mice, which showed increased or unchanged epithelial proliferative activity and epithelial population proportions comparable to controls (**Figures S5A, S5B**).

**Figure 5:**
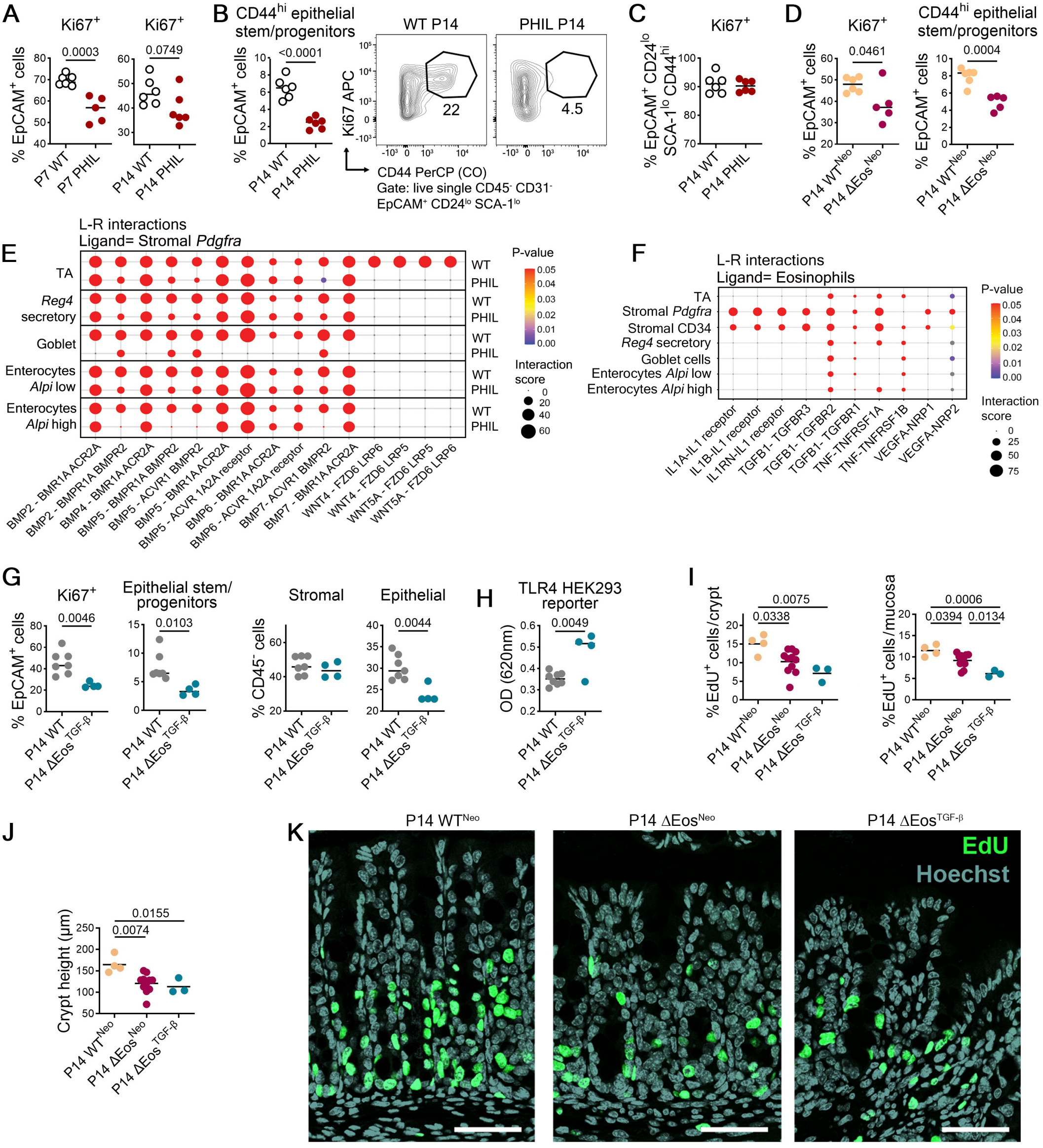
Eosinophil-derived TGF-β1 supports epithelial proliferation and stromal-epithelial communication. (A) Frequency of Ki67^+^ cells among EpCAM^+^ colonic (CO) epithelial cells in WT and PHIL littermates at postnatal P7 and P14. (B) Frequency of CD44^hi^ epithelial stem/progenitor cells among EpCAM^+^ cells in P14 WT and PHIL CO (left), and representative flow cytometry plots of Ki67 and CD44 expression, gated on live single CD45^−^ CD31^−^ EpCAM^+^ CD24^lo^ SCA-1^lo^ cells (right). Numbers indicate the percentage of cells within the gate. (C) Frequency of Ki67^+^ cells among EpCAM^+^ CD24^lo^ SCA-1^lo^ CD44^hi^ epithelial stem and progenitor cells in P14 WT and PHIL CO. (A-C) n=6 per group. (D) Frequency of Ki67^+^ cells (left) and of CD44^hi^ epithelial stem/progenitor cells (right) among EpCAM^+^ CO cells in P14 mice in which eosinophils were depleted by diphtheria toxin at P5, P7 and P10 (ΔEos^Neo^) and in Cre-negative littermates (WT^Neo^) (WT^Neo^ n=6, ΔEos^Neo^ n=5). (E, F) Predicted ligand-receptor (L-R) interactions in P14 WT and PHIL CO, using the CellPhoneDB algorithm. Dot size indicates the interaction score and colour the p value. (E) Selected ligand-receptor pairs are shown for stromal *Pdgfra*^+^ cells interacting with epithelial cell subpopulations. (F) Selected ligand-receptor pairs are shown for eosinophils interacting with CD45 negative cell populations. (G, H) P14 WT n=7, P14 ΔEos^TGF−β^ n=4. (G) Frequency of Ki67^+^ cells and of CD44^hi^ epithelial stem/progenitor cells among EpCAM^+^ cells, and of stromal and epithelial cells among CD45^−^ cells, in the CO of P14 WT (*Epx*-Cre^−^ × *Tgfb1*^*fl*/*fl*^) and eosinophil-specific TGF-β-deficient (ΔEos^TGF−β^, *Epx*-Cre^+^ × *Tgfb1*^*fl*/*fl*^) mice (WT n=7, ΔEos^TGF−β^ n=4). (H) HEK-Blue™ mTLR4 reporter cell activation by serum from P14 WT and ΔEos^TGF−β^ mice, quantified as NF-κB-induced SEAP activity by optical density (OD) at 620 nm. (I - K) P14 ΔEos^Neo^ n=4, ΔEos^Neo^ n=11,and ΔEos^TGF−β^ n=3. (I) Frequency of EdU^+^ cells per crypt (left) and per mucosal area (right) in P14 ΔEos^Neo^, ΔEos^Neo^ and ΔEos^TGF−β^ CO. (J) Crypt height in the same mice. (K) Representative confocal fields of view of EdU incorporation (green) and Hoechst nuclear counterstain (grey) in CO sections from P14 WT^Neo^, ΔEos^Neo^ littermates and age matched ΔEos^TGF−β^ mice. Scale bars: 50 μm. Data are presented as medians. Statistical analysis: two-tailed unpaired Student's t-test (A to D, G, H); one-way ANOVA with Tukey’s post hoc test (J, K); permutation test (E, F).

Given the central role of stromal signals in epithelial stem-cell maintenance and differentiation^4^, we next examined stromal-epithelial communication. Ligand-receptor analysis of our scRNA-seq dataset predicted reduced communication in P14 PHIL mice, with a marked decrease in BMP-associated interactions involving PDGFRα^hi^ fibroblasts (**Figure 5E**). Flow cytometry, nevertheless, showed no detectable changes in the relative proportions of PDGFRα^hi^ and PDGFRα^−^ CD34^+^ fibroblast populations in either PHIL or ΔEos^Neo^ mice (**Figures S5C, S5D**), suggesting that altered niche signalling was due to a redistribution of these major fibroblast populations.

To identify eosinophil-derived signals potentially involved in niche regulation, we analysed predicted interactions between eosinophils and structural cells using CellPhoneDB ^29^. This analysis highlighted the stromal compartment as a prominent potential interaction partner, including adhesion-related interactions and CCL11-CCR3 signalling (**Figures S5E, S5F**). Expression of *Ccl11*, encoding eotaxin-1, was detected in *Pdgfr* and *Cd34*-expressing fibroblast populations and in pericytes (**Figure S5G**), consistent with stromal recruitment of eosinophils. Among candidate eosinophil-derived mediators, TGF-β1 was predicted to engage receptors on stromal cells (Figure 5F), prompting us to examine its eosinophil-specific contribution.

Eosinophil-specific deletion of *Tgfb1* in *Epx*-Cre^+^ x *Tgfb1*^fl/fl^ (ΔEos^TGF-β^) resulted in reduced epithelial proliferative activity, higher stromal-to-epithelial cell ratio, smaller SCA-1^lo^ CD24^lo^ CD44^hi^ epithelial progenitor-like compartment at P14 (**Figure 5G**). Serum TLR4-stimulatory activity was also increased, consistent with enhanced systemic exposure to microbial products (**Figure 5H**). Reduced epithelial proliferation was independently supported by a lower fraction of EdU^+^ colonic epithelial cells following in vivo EdU administration in both ΔEos^TGF-β^ and ΔEos^Neo^ mice (**Figures 5I, 5K and S5H**). Both strains also exhibited shorter colonic crypts (**Figure 5J**).

To examine whether loss of eosinophil-derived TGF-β1 was associated with altered stromal niche-factor expression, we isolated CD45^−^ EpCAM^−^ CD31^−^ colonic stromal cells from P14 ΔEos^TGF-β^ mice and control littermates by flow cytometry. Cells from ΔEos^TGF-β^ mice expressed lower levels of *Rspo3* and *Bmp4*, whereas *Wnt2* and *Nog* expression did not differ detectably (**Figure S5I**). Thus, eosinophil-sderived TGF-β1 deficiency affected selected stromal signals involved in epithelial stem-cell maintenance and differentiation. The neonatal abnormalities were no longer detected in adult ΔEos^TGF-β^ mice (**Figure S5J**). These findings identify eosinophil-derived TGF-β1 as a regulator of neonatal epithelial proliferation and implicate stromal niche signalling as a potential mediator of this effect.

### Early-life eosinophil deficiency results in lasting microbial dysbiosis and immune alterations

Having identified alterations in epithelial growth and stromal niche signalling, we next asked whether eosinophil deficiency also affected the establishment of the intestinal microbiota. We profiled bacterial communities in PHIL mice and WT littermates from P1 to adulthood using 16S rRNA gene sequencing of proximal colonic tissue, where neonatal eosinophil enrichment was most pronounced (**Figure 1D**). PHIL mice had a lower bacterial load up to P14 (**Figure S6A**). Microbial α-diversity and observed richness were initially higher than in WT littermates, but this relationship reversed after P14, with both measures lower in adult PHIL mice (**Figures 6A, 6B and S6B; Table S1**).

**Figure 6:**
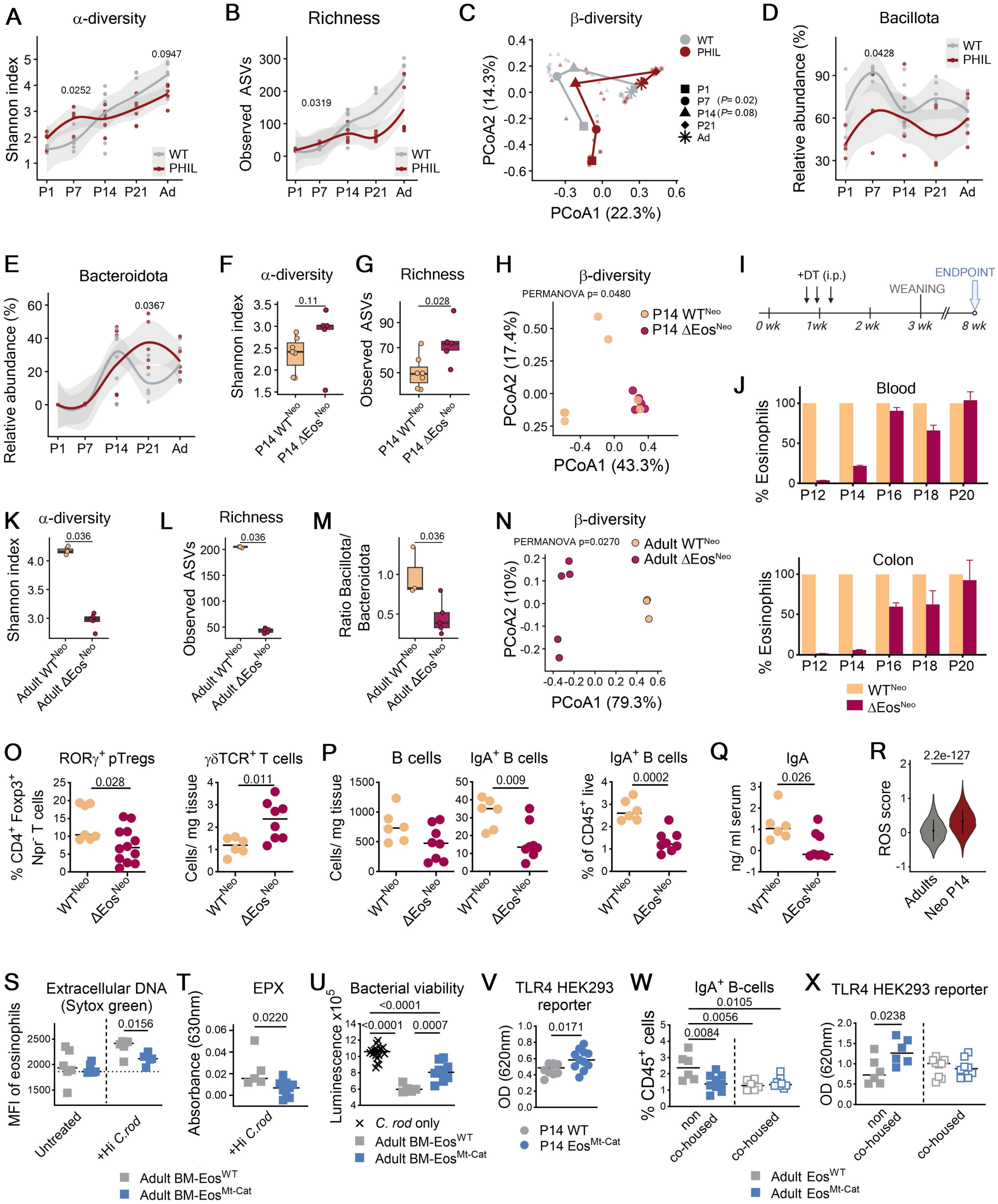
Early-life eosinophil deficiency results in lasting microbial dysbiosis and immune alterations. (A, B) Shannon diversity index (A) and observed amplicon sequence variants (ASVs) (B) of the proximal colon (CO) microbiota of wild type (WT) and eosinophil-deficient (PHIL) mice at postnatal day (P) 1, P7, P14, P21 and in adults (Ad), determined by full-length 16S rRNA gene sequencing. (C) Principal coordinates analysis (PCoA) of Bray-Curtis dissimilarities of the samples shown in (A). Symbols indicate timepoints, large symbols group centroids and lines the trajectory over time. p values indicate PERMANOVA within the respective timepoint. (D, E) Relative abundance of Bacillota (D) and Bacteroidota (E) in the same samples. (A to E) n=3-8 per group. (F to H) Shannon diversity index (F), observed ASVs (G) and PCoA of Bray-Curtis dissimilarities (H) of the CO microbiota of P14 WT^Neo^ and ΔEos^Neo^ littermates (WT^Neo^ n=7, ΔEos^Neo^ n=5). (I) Scheme of the diphtheria toxin (DT) treatment timeline. Mice expressing the DT receptor in eosinophils (ΔEos^Neo^, *Epx*-Cre^+^ × iDTR^fl/fl^) and Cre-negative littermates (WT^Neo^) received DT at P5, P7 and P10, were weaned at 3 weeks and analysed at 8 weeks of age. (J) Frequency of eosinophils in blood (top) and CO (bottom) of WT^Neo^ and ΔEos^Neo^ mice between P12 and P20, expressed relative to WT^Neo^ (n=2-5 per group per timepoint). (K to N) Shannon diversity index (K), observed ASVs (L), Bacillota to Bacteroidota ratio (M) and PCoA of Bray-Curtis dissimilarities (N) of the caecal microbiota of 8-week-old WT^Neo^ and ΔEos^Neo^ mice (WT^Neo^ n=3, ΔEos^Neo^ n=5). (O) Frequency of RORγt^+^ pTregs among CD4^+^ Foxp3^+^ Nrp1^-^ T cells (left) and number of γδTCR^+^ T cells per mg tissue (right) in the CO of WT^Neo^ and ΔEos^Neo^ littermates. (P) Number of B cells and of IgA^+^ B cells per mg tissue and frequency of IgA^+^ B cells among live CD45^+^ cells in the CO. (Q) IgA concentration in serum. (O to Q) WT^Neo^ n=6, ΔEos^Neo^ n=8. (R) ROS-associated module score in adult and P14 colonic eosinophils, calculated from the single-cell transcriptomes shown in Figure 3. (S, T) Extracellular DNA release, quantified by Sytox green fluorescence in culture supernatants (S), and EPX release, quantified by ELISA (absorbance at 630 nm) (T), by adult BM-Eos from WT (BM-Eos^WT^) and eosinophil-specific mitochondrial catalase (BM-Eos^Mt-Cat^) mice, left untreated or stimulated for 1.5 hours with 1% heat-inactivated *C. rodentium* (HiCR) (n=5 to 9 per group). (U) *C. rodentium* viability, measured by luminescence, after exposure to adult BM-Eos^WT^ or BM-Eos^Mt-Cat^, or bacteria alone (*C. rod* only, n=19) (n=5 to 9 per group). (V) HEK-Blue^™^ mTLR4 reporter cell activation by serum from P14 WT and Eos^Mt-Cat^ mice, quantified as NF-κB-induced SEAP activity by optical density (OD) at 620 nm (n=10-11 per group). (W, X) Frequency of IgA^+^ B cells among CD45^+^ cells in the CO (W) and HEK-Blue^™^ mTLR4 reporter cell activation by serum (X) of adult Eos^WT^ and Eos^Mt-Cat^ mice housed separately or co-housed (n=6-9 per group). Lines in (A, B, D, E) represent a locally estimated scatterplot smoothing (LOESS) fit with the 95% confidence interval; dots represent individual mice. Boxplots in (F, G, K to M) show the median and interquartile range, with whiskers extending to 1.5× the interquartile range. Data are presented as medians (O to Q, S to X) and as mean ± SEM (J). Statistical analysis: linear models with age, genotype and their interaction, and two-tailed Wilcoxon rank-sum tests at each timepoint (A, B, D, E), PERMANOVA (C, H, N), two-tailed Wilcoxon rank-sum test (F, G, K, L, M), two-tailed unpaired Student’s t-test (O to Q, T, V), one-way ANOVA (U, W, X) with Tukey’s post hoc test (R, S). Model statistics are given in Table S1.

Bray-Curtis β-diversity analysis identified age-dependent shifts in community composition in both genotypes, with the greatest separation between PHIL and WT mice at P7 and greater similarity in adulthood (**Figure 6C and Table S1**). This divergence reflected differences in the taxa establishing the microbial community. PHIL mice showed reduced abundance of Bacillota throughout the preweaning period (**Figure 6D and Table S1**) followed by increased Bacteroidota at P21 (**Figures 6E and S6C; Table S1**). Early communities were further characterised by increased Gammaproteobacteria levels, while *Ligilactobacillus* failed to expand in PHIL mice (**Figures S6D, S6E**).

To determine whether postnatal eosinophil deficiency was sufficient to alter microbial composition, we examined ΔEos^Neo^ mice following transient neonatal eosinophil depletion. At P14, these mice likewise showed increased observed richness, altered community composition and similar changes in phylum representation (**Figures 6F-6H and S6F, S6G**). Differential abundance (DA) analysis identified two *Ligilactobacillus* ASVs that were undetectable in ΔEos^Neo^ samples (**Figure S6H**).

We next investigated whether neonatal eosinophil depletion had lasting consequences on the adult microbiome. To this end, ΔEos^Neo^ mice and littermate controls were housed separately by genotype at weaning to limit microbial exchange and analysed at eight weeks of age (**Figure 6I**). Eosinophil numbers returned to control levels by P21 (**Figure 6J**), and scRNA-seq detected no major transcriptional differences between recovered eosinophils and those from controls (**Figure S6I**). Nevertheless, adult ΔEos^Neo^ mice exhibited reduced α-diversity and richness, distinct community composition and a lower Bacillota-to-Bacteroidota ratio, together with reduced levels of Bacillota and Deferribacterota (**Figures 6K-6N and S6J**). These persistent microbial differences coincided with an expanded γδ T-cell compartment, reduced representation of RORγt+ peripheral regulatory T cells, fewer IgA-expressing B cells and lower serum IgA levels (**Figures 6O-6Q**).

Overall, these findings show that transient neonatal eosinophil depletion has lasting consequences for microbial community composition and mucosal immunity, despite subsequent recovery of the eosinophil compartment.

### Mitochondrial ROS support eosinophil antibacterial activity

The microbial alterations following neonatal eosinophil depletion prompted us to investigate the effector mechanisms through which eosinophils influence microbial communities. P14 eosinophils showed higher ROS-associated transcriptional scores than adult eosinophils in our scRNA-seq dataset, consistent with greater DCFDA fluorescence measured by flow cytometry **(Figures 6R and S6K)**. To assess the contribution of mitochondrial ROS, we generated *Epx*-Cre × *mCAT*^*lsl/wt*^ mice (Eos^Mt-Cat^), in which eosinophil-targeted expression of human mitochondrial catalase enhances H_2_O_2_ scavenging. Upon microbial stimulation, BM-derived Eos^Mt-Cat^ displayed lower oxidative activity, released less extracellular DNA and EPX, and exhibited reduced bactericidal activity against *C. rodentium* in vitro **(Figures 6S-6U and S6L)**.

We next examined whether this impaired eosinophil effector function was accompanied by changes in the developing colon. At P14, the stromal to epithelial cell ratio and epithelial proliferation did not differ between genotypes **(Figure S6M)**, indicating that Eos^Mt-Cat^ mice do not reproduce the epithelial growth defects seen after eosinophil depletion. Serum from Eos^Mt-Cat^ mice did, however, elicit greater TLR4 reporter activation than control serum **(Figure 6V)**, consistent with increased systemic exposure to TLR4 ligands.

Microbiota profiling showed no significant differences in α-diversity or overall community structure at P14 **(Figures S6N-S6P)** but did identify taxon-specific differences. *Escherichia-Shigella, Desulfovibrio* and *Clostridioides* were detected more frequently in Eos^Mt-Cat^ mice, whereas *Turicimonas* and the *Lachnospiraceae* genus ASF356 genus were reduced **(Figure S6Q)**. In adulthood, Eos^Mt-Cat^ mice had fewer IgA-expressing B cells and lower serum TLR stimulatory activity than separately housed control littermates. Co-housing eliminated this difference by lowering IgA-expressing B-cell levels in WT **(Figures 6W, 6X)**, suggesting that the shared microbial environment influences this phenotype.

Together, these findings support a contribution of mitochondrial redox regulation to eosinophil antibacterial activity, with selective effects on early microbial composition and adult mucosal IgA responses in the absence of detectable epithelial growth defects.

### Neonatal eosinophil depletion enhances adult eosinophilic airway responses and HFD-induced liver injury

The persistent microbial and immune alterations following neonatal eosinophil depletion prompted us to examine their potential consequences for disease susceptibility in adulthood. Given the association between early-life microbiota perturbations and later allergic disease^9,30,31^, we subjected neonatally depleted ΔEos^Neo^ and WT^Neo^ mice to house dust mite (HDM) sensitisation and challenge at eight weeks of age **(Figure S7A)**. Although overall lung inflammation and goblet cell hyperplasia were comparable between groups **(Figure S7B, S7C)**, ΔEos^Neo^ mice exhibited greater eosinophil accumulation in bronchoalveolar lavage fluid (BALF) and lung tissue without detectable differences in the other cell populations examined **(Figures 7A and S7D)**. Furthermore, eosinophils displayed enhanced secretory activity **(Figure 7B)**. The proportion of CD101^+^ inflammatory eosinophils was higher in ΔEos^Neo^ lungs, together with increased tissue expression of *Il13* and *Il4* **(Figures 7C and 7D)**. By contrast, post-weaning eosinophil depletion (ΔEos^Adult^) did not enhance the eosinophilic response to HDM **(Figure S7E)**, supporting a developmental window during which eosinophil loss influences subsequent airway responses.

**Figure 7:**
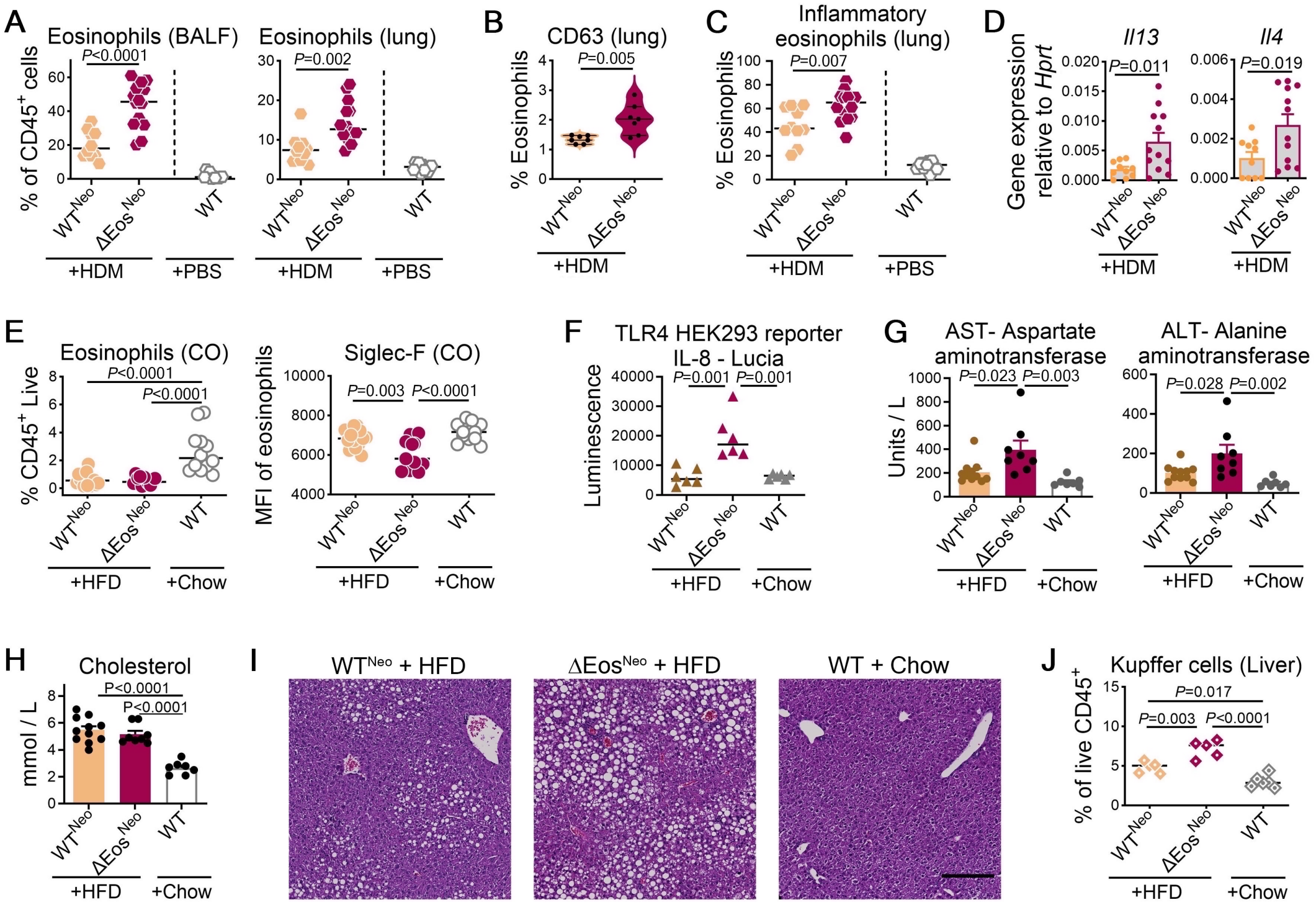
Neonatal eosinophil depletion enhances adult eosinophilic airway responses and HFD-induced liver injury. (A, C, D) WT^Neo^ n=10, ΔEos^Neo^ n=12. (A) Frequency of eosinophils in the bronchoalveolar lavage fluid (BALF) (left) and lungs (right) of WT^Neo^ and ΔEos^Neo^ mice challenged with house dust mite (HDM) or with PBS. (B, C) Frequency of CD63^+^ eosinophils (B) and of CD101^+^ inflammatory eosinophils (C) in the lungs of WT^Neo^ and ΔEos^Neo^ mice following HDM or PBS challenge (B: WT^Neo^ n=7, ΔEos^Neo^ n=7). (D) Expression of *Il13* and *Il4* normalised to *Hprt* in lung tissue of WT^Neo^ and ΔEos^Neo^ mice challenged with HDM. (E) Frequency and Siglec-F mean fluorescence intensity (MFI) of colonic (CO) eosinophils in WT^Neo^ and ΔEos^Neo^ mice fed a high-fat diet (HFD) and in chow-fed WT mice (HFD: WT^Neo^ n=15, ΔEos^Neo^ n=12; chow: WT n=12. (F) HEK-Blue-Lucia^™^ mTLR4 (NF-κB/IL-8) reporter cells were stimulated for 24 h with serum from HFD-fed WT^Neo^ and ΔEos^Neo^ mice and from chow-fed WT mice. IL-8 pathway activation was quantified by luciferase activity in the supernatant using QUANTI-Luc^™^ (WT^Neo^ n=6, ΔEos^Neo^ n=6, WT n=6). (G, H) Aspartate aminotransferase (AST) and alanine aminotransferase (ALT) units per litre (G) and cholesterol concentration (mmol per litre) (H) in serum of HFD-fed WT^Neo^ and ΔEos^Neo^ mice and chow-fed WT mice (WT^Neo^ n=8, ΔEos^Neo^ n=11, WT n=7). (I, J) Representative hematoxylin and eosin (H&E) staining (I) and frequency of Kupffer cells among live CD45^+^ leukocytes (J) in the liver of HFD-fed WT^Neo^ and ΔEos^Neo^ mice and chow-fed WT mice (WT^Neo^ n=5, ΔEos^Neo^ n=5, WT n=6). Data are presented as medians (A, C, E, F, J) and as mean ± SEM (B, D, G, H). Statistical analysis: two-tailed unpaired Student’s t-test (B, D) and one-way ANOVA (A, C, E, F, G, H, J) with Tukey’s post hoc test. (A-E) Data pooled from two independent experiments.

We next tested whether neonatal eosinophil depletion also increased susceptibility to high-fat diet (HFD)-induced hepatic steatosis, a condition associated with microbiota alterations and intestinal permeability^32^. ΔEos^Neo^ and WT^Neo^ controls received HFD for 11-12 weeks after weaning, with parallel groups maintained on chow **(Figure S7F)**. Consistent with previous reports^33^, HFD feeding reduced colonic eosinophil abundance and altered their phenotype, with lower Siglec-F and CD80 expression and higher CD11b expression. These changes were more pronounced in ΔEos^Neo^ **(Figures 7E and S7G, S7H)**. Under HFD, ΔEos^Neo^ mice also exhibited greater serum TLR4-stimulatory activity and higher serum aspartate aminotransferase (AST) and alanine aminotransferase (ALT) **(Figure 7F, 7G)**, consistent with increased liver injury, whereas serum cholesterol levels did not differ between genotypes **(Figure 7H)**. Histological analysis revealed more severe hepatic steatosis in ΔEos^Neo^ mice, with increased proportion of Kupffer cells **(Figures 7I, 7J)**.

Collectively, these findings show that transient neonatal eosinophil depletion increases susceptibility to eosinophilic airway responses and diet-induced hepatic steatosis and injury in adulthood. These outcomes extend the consequences of early eosinophil loss beyond the intestine, although the contribution of persistent microbiota alterations remains to be established.

## Discussion

The transition from intrauterine to postnatal life represents both opportunities and vulnerabilities for the developing immune system. Microbial colonisation at birth requires immune cells to rapidly adopt protective programs with heightened local activation, while simultaneously avoiding excessive inflammation that can have harmful effects on tissue development^34^. As adaptive immunity is still developing, innate immune cells play an important role during the neonatal period and often differ in function from their adult counterparts^35-37^.

Our study identifies a developmentally specialised population of eosinophils that expands before weaning and supports epithelial growth, stromal signalling, barrier maturation and microbiota establishment. Transient depletion causes microbial and immune changes that persist after eosinophil recovery, highlighting the lasting consequences of their absence during intestinal development.

Eosinophils accumulated across several compartments, with peaks spanning the second and third weeks of life. This pattern is consistent with the reported accumulation of CD63^+^ and CD80^+^ eosinophils in the neonatal thymus^38^ and a peak of activated eosinophils infiltrating the neonatal lung at P10-P14 during primary septation of alveolarisation^20^. Transient eosinophil expansion therefore appears to be a shared developmental feature, although its timing and contribution may differ between tissues.

Neonatal eosinophils displayed distinct phenotypic and transcriptional features across BM, blood and colon that persisted after differentiation in vitro and transfer into adult recipients. The presence of these neonatal features in germ-free mice, together with differences from conventionally colonised neonates, supports intrinsic programming that is further modified by microbial signals. This aligns with emerging concepts in developmental immunology, where early immune cells combine intrinsic programming with selective plasticity^39^. The shared phenotypic and transcriptional features observed between human and murine neonatal eosinophils suggest that aspects of this developmental program are conserved across species. Whether this program results from a distinct developmental origin or from progenitors seeded during different haematopoietic waves remains to be determined.

Functionally, neonatal eosinophils combined increased activation and secretion-associated markers with reduced granule-protein expression and granularity. Transcriptional differences were already detectable in BM progenitors, suggesting that this specialisation begins early during differentiation. Reduced granule-protein content has also been reported in neonatal neutrophils^45^. Thus, reducing the cytotoxic arsenal of granulocytes in early life may represent an important developmental adaptation to balance host defence mechanisms with the need to limit inflammation toward the colonising microbiota. Interestingly, neonatal eosinophils killed *C. rodentium* less efficiently in vitro but upregulated the calprotectin genes *S100a8* and *S100a9* and showed increased intracellular ROS signals, indicating selective changes in their effector functions rather than a general loss of activity.

Within the colon, neonatal eosinophils localised near crypt bases and the submucosa, where stromal cells support epithelial development. Their absence caused an early permeability defect followed by junctional remodelling. By P14, macromolecular permeability no longer differed between genotypes, while tricellulin levels were increased at tricellular contacts. Since tricellulin restricts macromolecular passage^28^, this increase may reflect a compensatory response. In contrast, bicellular junctions showed fewer strand branches, potentially weakening network connectivity and increasing susceptibility to local disruptions^40^, although this remains to be tested. Particle-type strands were also more common, indicating altered ultrastructure without establishing changes in molecular composition or barrier function^41^. The preferential enrichment of tricellulin at tricellular contacts may explain why its increase did not produce a more complex bicellular network. Thus, comparable measured permeability can coexist with altered junctional architecture. Serum TLR4-stimulatory activity remained elevated at P14, suggesting that normalisation of dextran permeability does not necessarily coincide with reduced systemic exposure to microbial products. However, this activity also depends on LPS composition and clearance and therefore cannot be attributed solely to intestinal permeability^42,43^.

Our findings further suggest that neonatal eosinophils support epithelial growth and the organisation of the surrounding stroma. Eosinophil deficiency reduced the proportion of epithelial cells, increased the stromal-to-epithelial cell ratio and led to greater collagen deposition, indicating changes in both tissue composition and extracellular matrix remodelling. These observations are in line with previous studies showing that intestinal eosinophils regulate matrix turnover and tissue architecture^14,17^ and contribute to epithelial differentiation during reproduction^44^. A recent study further showed that eosinophils promote postnatal smooth muscle differentiation and maturation in small-intestinal villi in a TGF-β-dependent manner, supporting a broader contribution to intestinal stromal development^45^. Increased collagen deposition and myeloid activation in eosinophil-deficient neonates may reflect secondary responses to epithelial stress and barrier dysfunction. Moreover, the normalisation of epithelial proportions in adulthood suggests that eosinophils are particularly important during early intestinal growth, with other mechanisms subsequently compensating for their absence.

Our data identify eosinophil-derived TGF-β1 as a contributor to neonatal epithelial proliferation, potentially through its effects on stromal signalling. Subepithelial fibroblasts provide spatially organised signals that regulate epithelial stem-cell maintenance and differentiation^4,46^. Notably, reduced predicted BMP interactions in PHIL mice, together with lower stromal *Rspo3* and *Bmp4* expression after eosinophil-specific *Tgfb1* deletion, suggest that eosinophils help maintain this signalling environment. In intestinal injury models, TGF-β1 has been shown to act on both stromal and epithelial cells, modifying mesenchymal signalling and inducing a foetal-like epithelial program through YAP-SOX9 activation^47^. These findings provide a possible mechanism for supporting epithelial growth, although regeneration after injury and normal neonatal development are distinct settings. Although our findings establish that eosinophil-derived TGF-β1 contributes to this phenotype, it remains unclear whether they act through stromal cells, directly on the epithelium, or both.

Early microbial colonisation shapes the composition of microbial communities in adulthood^49^. Previous studies have linked eosinophils to microbial alterations in mice, although the underlying mechanisms and affected taxa have varied between studies^13,16,50^. Here, eosinophil deficiency was associated with lower early bacterial load, impaired establishment of Bacillota commensals, including Lactobacillaceae and Lachnospiraceae, and increased representation of facultative anaerobic opportunists such as *Escherichia-Shigella*. Changes at P14 following transient neonatal depletion resembled those observed at a slightly earlier stage in PHIL mice, suggesting disruption of the normal sequence of colonisation.

Our data further implicate mitochondrial redox regulation in the antibacterial functions through which eosinophils may influence microbial assembly. Enhanced mitochondrial H_2_O_2_ scavenging reduced extracellular DNA and EPX release and impaired bacterial killing, consistent with previous evidence for ROS-dependent DNA release^51,52^. Selective microbial differences and increased serum TLR4-stimulatory activity occurred without detectable changes in epithelial proliferation or tissue composition, suggesting that antimicrobial activity contributes alongside cytokine-dependent effects on tissue. Rather than acting exclusively on individual species, neonatal eosinophils may influence the establishing microbial community through several effectors, including ROS, extracellular DNA-associated mechanisms and antimicrobial proteins. Environmental and housing conditions likely determine whether neonatal microbial imbalance resolves into a stable configuration or progresses to disease promoting dysbiosis^9,30^.

Microbial differences persisted into adulthood after transient neonatal depletion, despite eosinophil recovery, consistent with lasting effects of colonisation history^49^. These changes coincided with altered regulatory T-cell populations and reduced IgA responses, pointing to a durable impact on microbial-immune interactions. Neonatally depleted mice also developed stronger eosinophilic responses to HDM and more severe hepatic steatosis under high-fat feeding. Because depletion was systemic, these outcomes cannot be attributed specifically to altered intestinal microbiota and may also reflect developmental effects in other tissues. Nevertheless, they demonstrate that eosinophil loss during early life can influence later responses to environmental challenges, even after the population recovers. These findings raise the broader question of how immune cells acting during critical developmental windows shape tissue function and host-microbial relationships later in life.

## Material and Methods

### Mice

Mouse experiments were conducted at the University of Zurich, Tel Aviv University, and Westlake University. All animal procedures performed at the University of Zurich complied with Swiss federal regulations and were approved by the Cantonal Veterinary Office. Experiments at Tel Aviv University were approved by the institutional Animal Care Committee and conducted in accordance with institutional guidelines. Animal experiments at Westlake University were conducted in accordance with the guidelines of the Institutional Animal Care and Use Committee (protocol AP#24-120-2-XHP).

Experimental cohorts included mice aged from birth (postnatal day 0, P0) to 16 weeks, with both sexes represented and randomly assigned to treatment groups. Procedures, including treatments and study terminations, were performed by multiple investigators. Sample identifiers were numerically coded during processing and analysis to ensure blinding. For postnatal kinetic analyses, mice were analysed at P0, P4, P7, P14 and P21 and as adults (8 weeks).

The following strains were used: C57BL/6J, C57BL/6-Gt(ROSA)26Sortm1(HBEGF)Awai/J (iDTR); B6.SJL-Ptprc^a^ Pepc^b^/BoyJ (CD45.1); C57BL/6J-Tgfb1em2Lutzy/Mmjax (*Tgfb1*^fl/fl). mice were obtained from The Jackson Laboratory. C57BL/6JRj and BALB/c mice were obtained from Janvier. B6.Cg-Tg(Cd3d-Il5)NJ.1638Nal/JleeJ (*Il5*-Tg) were obtained from H. U. Simon (University of Bern), eosinophil-deficient B6.Cg-Tg(Epo-DTA)#Nal/JleeJ (PHIL) and B6.Cg-Epxtm1.1(cre)Jlee/JleeJ (Eo-Cre) mice were generously provided by J. J. Lee and E. A. Jacobsen (Mayo Clinic). C57BL/6J-Gt(ROSA)26Sor<tm1(CAG-Cat/Cox8a)Jpbol (mt-Cat) mice were provided by J. P. Bolaños. Germ free (GF) mice were provided by E. Slack (ETH).

Mice were housed under specific pathogen-free conditions in accredited facilities, maintained on a 12-hour light/dark cycle, and had ad libitum access to chow (control diet, CD) or Surwit diet without sucrose (high-fat diet, HFD) and water, unless otherwise stated. Germ-free mice were kept in open-top cages within flexible-film isolators, receiving autoclaved food and water and HEPA-filtered air.

At experimental endpoints, mice were euthanized by gradually increasing CO_2_ concentrations, or via decapitation for pups aged ≤14 days.

### Adoptive transfer

Bone marrow-derived eosinophils (BM-Eos) were generated from 14-day-old or 12-week-old male and female C57BL/6J mice as described below. A total of 1 × 10^7^ BM-Eos were resuspended in 200 µL of sterile phosphate-buffered saline (PBS) and intravenously transferred into 8–12-week-old CD45.1 congenic recipient mice of both sexes. Recipient tissues were collected 72 h after transfer.

### Diphtheria toxin (DT) treatment

For conditional eosinophil depletion, mice received intraperitoneal injections of diphtheria toxin (DT) at a dose of 5 ng/g body weight, diluted in sterile PBS to a final volume of 50 µL for neonatal mice and 100 µL for adult mice. DT was administered according to the respective experimental schedule.

### FITC-dextran intestinal permeability assay

Mice received 40 kDa fluorescein isothiocyanate-conjugated dextran (FITC-dextran) by oral gavage at a dose of 0.6 mg/g body weight. Four hours after administration, mice were euthanized, and approximately 200 µL of blood was collected into BD Microtainer serum separator tubes. Serum was obtained by centrifugation at 10,000 × g for 3 min and diluted 1:1 in PBS. Fluorescence was measured using an Infinite 200 PRO microplate reader (TECAN) at excitation and emission wavelengths of 490 and 520 nm, respectively.

### House dust mite (HDM) challenge

To model allergic inflammation, 12-week-old male and female mice were sensitised intraperitoneally with 20 µg of house dust mite (HDM) allergen (*D. pteronyssinus*), emulsified in 200 µL of aluminium hydroxide (Alum; 2.25 mg/mL in PBS) on days 0 and 14. Mice were then challenged intranasally with 25 µg of HDM allergen in 50 µL PBS on days 28, 29, and 30. Lung tissues were harvested on day 31.

### High-fat diet (HFD) feeding

Upon weaning, mice were maintained on either a standard chow diet or a high-fat diet (HFD) for 12 weeks after weaning. HFD was obtained from ssniff (59% kcal fat, 15% kcal protein, 26% kcal carbohydrates). Body weight was monitored two to three times per week throughout the feeding period.

### Preparation of single-cell suspensions from tissues

#### Blood

Peripheral blood was collected post-mortem via cardiac puncture into a buffer containing 2% bovine serum albumin (BSA) and 5 mM EDTA in PBS and red blood cells were lysed by brief exposure to ice-cold distilled water for 30 seconds followed by a PBS wash.

#### Bone marrow

Femurs and tibias were flushed with complete RPMI-1640 medium using a 23-gauge needle. The cell suspension was filtered through a 40-μm cell strainer, and red blood cells were lysed by brief exposure to ice-cold distilled water for 30 seconds followed by a PBS wash.

#### Intestinal tissues

##### Immune cells

The colon and small intestine were excised, cleared of fecal matter, and opened longitudinally. Payer’s patches were removed from the small intestine. The tissues were cut into 1–2 cm segments and washed twice in a shaking incubator at 37°C for 25 minutes in wash buffer (2% BSA, 100 U/mL penicillin-streptomycin, 5 mM EDTA in HBSS). Tissues were rinsed in cold PBS and digested for 30 min for P0–P21 mice or 50 min for mice older than P21 minutes at 37°C in RPMI-1640 medium containing 10% foetal bovine serum (FBS), 100 U/mL penicillin-streptomycin, 15 mM HEPES, 0.05 mg/mL DNase I, and either 250 U/mL collagenase type IV and type VIII. The resulting suspension was filtered through a 70-μm strainer, centrifuged at 500 x g for 8 minutes, and subjected to a 40/80% Percoll density gradient centrifugation at 2,100 × g for 18 minutes at 20°C (no brake). The interface was collected and washed in PBS.

##### Non-haematopoietic cells

The colon was excised, cleared of fecal matter, and opened longitudinally. The tissue was cut into 1–2 cm segments and initially washed in a shaking incubator at 37°C for 15 minutes in wash buffer (2% BSA, 100 U/mL penicillin-streptomycin, 5 mM EDTA in HBSS) and subsequently washed in a shaking incubator at 37°C for 25 minutes in wash buffer (2% BSA, 100 U/mL penicillin-streptomycin in HBSS). The tissue was digested for 30 min for P0–P21 mice or 50 min for mice older than P21 at 37°C in RPMI-1640 medium containing 10% foetal bovine serum (FBS), 100 U/mL penicillin-streptomycin, 15 mM HEPES, 0.05 mg/mL DNase I, and either 250 U/mL collagenase type IV and type VIII. The resulting suspension was filtered through a 70-μm strainer, centrifuged at 500 x g for 8 minutes.

##### Lung

Lungs were perfused with PBS, excised, and minced. Tissue fragments were digested for 50 minutes at 37°C in complete medium (RPMI-1640 supplemented with 10% FBS, 100 U/mL penicillin-streptomycin, 0.05 mg/mL DNase I, and 500 U/mL collagenase type IV. Digests were filtered through a 70-μm strainer and mechanically dissociated using syringe plungers.

##### Magnetic cell enrichment

Eosinophils were magnetically enriched using anti-mouse Siglec-F MicroBeads (Miltenyi Biotec) according to the manufacturer’s instructions. CD45^+^ immune cells were enriched using anti-CD45 MicroBeads, and the CD45^−^ fraction was recovered from the flow-through.

##### Cord blood and peripheral blood processing

Human cord blood and adult peripheral blood samples used for single-cell RNA sequencing flow cytometry characterisation were obtained with informed consent and in accordance with protocols approved by the Cantonal Ethics Committee of Zurich, Switzerland (BASEC-Nr.: 2019-00837).

Following Ficoll-Paque PLUS density gradient centrifugation at 400 × g for 30 minutes at room temperature (RT), the non-PBMC (granulocyte-rich) fraction was recovered. For flow cytometry, samples were subjected to red blood cell lysis by brief exposure to ice-cold distilled water for 30 seconds prior to staining.

For single-cell RNA sequencing (scRNA-seq), eosinophils were enriched from the granulocytic fraction via negative selection using the MACSxpress Whole Blood Eosinophil Isolation Kit, following the manufacturer’s instructions.

##### Paired maternal and cord blood flow cytometry

Paired maternal peripheral blood (PB) and neonatal cord blood (CB) samples were obtained with informed consent and in accordance with protocols approved by the Ethics Committee of the University of Münster, Germany (study number 2023-489-f-S). For flow cytometry, EDTA-anticoagulated blood was subjected to red blood cell lysis using Red Blood Cell Lysis Buffer (BioLegend) for 20 minutes on ice. After washing, cells were resuspended in HANKS buffer (HBSS without Mg^2+^ and Ca^2+^, 0.06% BSA, 0.3 mM EDTA), and Fc receptors were blocked using Human TruStain FcX (BioLegend). Cells were then stained with fluorophore-conjugated antibodies in Cell Staining Buffer (BioLegend) for 20 minutes on ice prior to acquisition. Samples were acquired on a Cytek Aurora 5L (Cytek Biosciences) and analysed using FlowJo (v10.10.1, BD Biosciences). Eosinophil numbers per mL of blood were determined by volumetric counting on the Cytek Aurora.

### Single-cell capture and library preparation

Whole-transcriptome profiling of magnetically enriched eosinophils, total bone marrow (BM) cells, and CD45^+^/CD45^−^ colonic fractions was performed using the BD Rhapsody Single-Cell Analysis System (BD Biosciences). Cells were pooled from 3–5 mice per sample. Tissue dissociation and cell enrichment procedures are detailed above. Cell viability and quality were assessed by flow cytometry prior to downstream processing.

Eosinophils, BM cells, and CD45^+^ cells were labelled using the BD Mouse Single-Cell Multiplexing Kit, while CD45^−^ cells were labelled using a custom BD Single-Cell Multiplexing Set (Rat Anti-Mouse MHC-H2 Class I), following the manufacturer’s instructions.

Briefly, 1×10^6^ cells per condition were resuspended in staining buffer (1% BSA, 5 mM EDTA in PBS) and incubated with the appropriate sample tag for 20 minutes at room temperature. Cells were then transferred to 5-mL polystyrene tubes, washed twice with 2 mL staining buffer, and centrifuged at 400 × g for 5 minutes. Pellets were resuspended in 1 mL staining buffer for counting.

Up to four barcoded samples (10,000–20,000 cells each; total 60,000 cells) were pooled, centrifuged at 400 × g for 5 minutes, and resuspended in 650 µL BD Sample Buffer supplemented with 1:1,000 SUPERase•In RNase Inhibitor (20 U/µL) and NxGen RNase Inhibitor (40 U/µL).

BD Rhapsody cartridges were super-loaded with 60,000 cells each. Single-cell capture was performed using the BD Rhapsody Express Single-Cell Analysis System, according to the manufacturer’s protocol.

cDNA libraries were generated using the BD Rhapsody Whole Transcriptome Analysis Amplification Kit, following the BD Rhapsody System mRNA Whole Transcriptome Analysis (WTA) and Sample Tag Library Preparation workflow.

### Quality control of libraries and sequencing

After libraries were prepared their quality was determined on a Qubit 4 fluorometer (Thermo Fisher Scientific) using dsDNA high-sensitivity (HS) reagents (Life Technologies #Q32854) and on a TapeStation 4200 system (Agilent Technologies) using HS D1000 or D5000 reagents and tapes (Agilent #5067-5585, #5067-5584, #5067-5593, #5067-5592). Libraries prepared with the BD Rhapsody RNA capture bead version 1 (samples: eos *Il5*-Tg CO neo P14, eos *Il5*-Tg SI neo P14) were sequenced paired-end using a SP100 reagent kits (100 cycles) on an Illumina NovaSeq6000 with 20% PhiX and the following read configuration: R1: 60 bp, R2: 62 bp, index read: 8 bp. Libraries prepared with the BD Rhapsody enhanced beads (samples: CD45^+^ CO neo P14 WT, CD45^+^ CO neo P14 PHIL, CD45^+^ CO adult WT, CD45^-^ CO neo P14 WT, CD45^-^ CO neo P14 PHIL, eos *Il5*-Tg neo P14 BM, eos *Il5*-Tg neo P14 blood, CD45^+^ CO neo P21 ΔEos^neo^ and CD45^+^ CO neo P21 WT^neo^) were sequenced with the read configuration R1: 51 bp, R2: 71 bp and index read: 8 bp using 1% PhiX spike-in. The sequencing was done either on an Illumina NovaSeq 6000 using the SP100 protocol (sample: CD45^+^ CO neo P14 PHIL, CD45^+^ CO neo P14 WT) or on an Illumina NovaSeq X Plus using 1 lane of a 10B flow cell (samples: CD45^+^ CO adult WT, CD45^-^ CO neo P14 PHIL, CD45^-^ CO neo P14 WT, eos *Il5*-Tg neo P14 BM and eos *Il5*-Tg neo P14 blood, CD45^+^ CO neo P21 ΔEos^neo^ and CD45^+^ CO neo P21 WT^neo^). The sequencing depth for all samples was estimated to be around 20,000 reads/cells for the WTA libraries and 100 read/cell for the sample tag libraries.

### Single-cell RNA-seq data pre-processing

Demultiplexing of raw BCL files was done using Bcl2fastq (v2.20.0.433, Illumina). FASTQ read 1 and read 2 files were then further processed on the Seven Bridges Genomics platform using the BD Rhapsody™ WTA analysis pipeline (v1.12.1) with default settings.

### Single-cell RNAseq downstream analysis

Gene count matrices for each sample were then further analysed using R (v4.3). Most analysis was done with Seurat V5^65^ (v5.2.0). Additionally, for plotting ggplot2^67^ (v3.5.1) and ComplexHeatmap^66^ (v2.18.0).

### Quality control, normalisation, scaling and clustering

Count matrices were converted to Seurat objects using the Seurat function ‘CreateSeuratObject’ with initial cutoffs of min.cells = 3 and min.features = 100 for mouse and 200 for human data (eos CB and eos PB). Most doublets were already removed during sample tag allocation during the upstream WTA analysis pipeline, but to account for additional doublets an upper cutoff of 5,000 genes per cell (samples: eos *Il5*-Tg neo P14 CO and eos *Il5*-Tg neo P14 SI) or 6,000 (samples: eos *Il5*-Tg neo P14 blood, eos *Il5*-Tg neo P14 BM, eos *Il5*-Tg neo P14 spleen, CD45^+^ CO adult WT, CD45^+^ CO neo P14 WT, CD45^+^ CO neo P14 PHIL, CD45^-^ CO neo P14 WT, CD45^-^ CO neo P14 PHIL, CD45^+^ CO neo P21 ΔEos^neo^ and CD45^+^ CO neo P21 WT^neo^) were applied. To remove low-quality cells, cells were removed with more than 30 % of reads allocated to mitochondrial genes. Due to a high fraction of ambient RNA, we applied decontX^84^ (v1.0.0), a Bioconductor package that estimates and further removes reads from contaminations in individual cells, to the CD45^+^ CO samples (neo P14 PHIL, neo P14 WT, adult WT) and the human samples (eos CB and es PB). Counts from all samples were log normalised using the Seurat function ‘NormalizeData’ and scaled using the function ‘ScaleData’ while regressing out differences in nFeature_RNA, nCount_RNA and percent.mt. For CD45^-^ CO data (neo P14 PHIL and WT), the Seurat function ‘SCTransform’ was used instead, which combines all these steps. For clustering the Louvain algorithm with multilevel refinements was used on 10-15 significant principal component dimensions. Principal component analysis (PCA) was done with the highest 2,000 variable features. Clusters were visualised using Uniform Manifold Approximation and Projection (UMAP).

#### Data integration

For eosinophil from *Il5-*Tg samples the label transfer approach from the Seurat package was used. Thereby, we used a previously published *Il5-*Tg adult mouse eosinophils reference (tissues: BM, blood, spleen, CO, SI, STO)^27^. The UMAP coordinates and annotated labels from the reference were projected onto the neo P14 data during two separate analyses (*Il5-*Tg CO and SI; or *Il5-*Tg CO, SI, BM and blood). In case of the CO, cells with prediction scores lower than 0.6 were investigated further. Their quality was assessed by the percentage of mitochondrial genes and number of feature genes, which was sufficiently good in both cases. And, based on the top DEGs we decided to group them with the active eosinophil subset because of the high overlap of their gene expression. For the label transfer with all tissues all transferred predicted cell type labels were used because prediction scores were sufficiently high (mean 0.81). Additionally, the same approach was used to map CO WT eosinophil to *Il5-*Tg CO eosinophils.

CD45^+^ (adult and neo P14; neo P21 separate) and CD45^-^ datasets were merged respectively without batch effect correction due to sufficient overlap.

CB and PB human derived eosinophils were integrated using the fast mutual nearest neighbours (FastMNN) approach (‘FastMNNIntegration’ Seurat function). This approach was also used for BM derived precursor cells to integrate adult and neo P14 *Il5-*Tg BM datasets. The adult dataset was also derived from^27^.

#### Annotation

From the *Il5-*Tg neo P14 samples (CO, SI, blood, BM, spleen) first eosinophils were extracted based on *Siglecf* gene expression, one of the most common eosinophil markers, and positive signals for eosinophils according to the SingleR^69^ (v2.4.1) workflow, a package for automated cell annotation, with the murine ImmGen^70^ (Immunological Genome Project) data as reference. To annotate eosinophil subtypes the label transfer Seurat workflow was used to transfer annotated labels from an adult eosinophil reference^27^ (see section *Data integration* for more details).

CD45^+^ (adult and neo P14; neo P21 separate) and CD45^-^ samples were merged respectively, clustered as explained above and broadly annotated using automated annotation with the aforementioned SingleR^69^ (v2.4.1) approach. Broadly annotated clusters were then sub-clustered using the Seurat function ‘FindSubCluster’ and annotated according to the DEGs per cluster and known marker genes. Enrichment of DEGs within certain cell types was crosschecked using the PangloaDB web tool^71^. Clusters were removed if they showed either very little number of features (empty droplets), very high levels of mitochondrial genes (low quality) or very high levels of number of features in combination with gene expression from multiple cell types (doublets). The following references were used for the CD45^+^ cells^85-87^, CD45^-^ cells^88,89^and BM derived precursor cells (MPP: multipotent progenitors and GMP: granulocyte-monocyte precursors)^90-92^.

From the CB and PB datasets, first eosinophils were extracted based on DEGs and the positive expression of the canonical marker gene *CLC*. Eosinophil subclusters were then further annotated as precursors and B-Eos like based on known marker genes (*PRG, EPX*, etc. for precursors and *ALOX15, PRSS33, PIK3R6, SMPD3*, etc. for B-Eos-like^27,93^.

#### Cell type proportional differences between conditions

Cell type proportions for each condition were calculated and plotted in a barplot. To estimate statistical differences between conditions a permutation test was conducted using the R package scProprtionTest^72^ (v0.0.0.9000). P-values were adjusted using the Benjamini-Hochberg (BH) procedure. The magnitude difference of cell type proportions between conditions was calculated via bootstrapping which returns a confidence interval as log2FD (log2 fold difference). A difference was determined as being significant if the following conditions were met: FDR p-value < 0.05 and log2FD > 0.26.

#### Differential gene expression analysis

To extract DEGs from each cluster for annotation the Seurat function ‘FindAllMarkers’ was used, and DEGs between two conditions were analysed using the Seurat function ‘FindMarkers’. For mouse data, where each sample is a pool of cells from multiple mice, a non-parametric Wilcoxon rank sum test with Bonferroni correction to adjust p-values was applied. For human data, where we sequenced individual samples, we used the DESeq2(Love et al., 2014) approach on pseudobulks. Pseudobulks per sample were generated by calculating the sum of gene counts across all cells using the ‘AggregateExpression’ Seurat function. Then genes with fewer than 10 counts across pseudobulks were removed before fitting of a negative-binomial generalized linear model (GLM) with design ∼type (CB and PB). Subsequently, the CB-versus-PB contrast was tested with a Wald test and resulting p-values were corrected with the Benjamini-Hochberg method.

#### Gene set enrichment analysis

Two approaches were used for gene set enrichment analysis: singleseqgset^94^ (v0.1.2.9000) and PROGENy^33^ (v1.24.0). Singleseqgset, a method further developed from the Correlation Adjusted Mean Rank gene set test (CAMERA)^95^ was performed on log-normalised expression count matrices from different conditions to calculate log fold-changes (logFC) between conditions, followed by a variance inflated Wilcoxon rank sum test to test enrichment or depletion of gene sets. Resulting p-values were adjusted for multiple testing using the Bonferroni method and z-scores were used to identify enrichment or depletion (positive = enrichment, negative = depletion). The following collections from the Molecular Signature Database (MSigDB)^73,96^ were used: Kyoto Encyclopedia of Genes and Genomes (KEGG), BP (Biological Process), Reactome and Hallmarks; loaded in R with the package msigdbr (v7.5.1) (https://github.com/DavisLaboratory/msigdb).

#### ROS-associated module score computation

Genes for the ROS-associated module (Atox1, Cat, Ccs, Glrx, Ipcef1, Ncf1, Ncf2, Ncf4) were manually curated from literature (ref: Cell 2023, S0092-8674(23)00977-7).

#### Regulon activity analysis

To analyse activity of regulons between conditions we applied SCENIC^32^ (v1.3.1) with default parameters. Thereby, the gene expression matrix was first filtered (minCountsPerGene = 3*.01*ncol(exprMat), minSamples = ncol(exprMat)*.01) and then used to calculate spearman correlations using the SCENIC function ‘runCorrelation’. To infer transcription factor targets GENIE3^101^ (v1.24.0) was applied after. For each cell a co-expression network was then calculated called gene regulatory networks (GRNs) and their activity score was computed using the AUCell^32^ (v1.24.0) algorithm. To make the comparison between conditions easier scores were binarized. The difference in regulon activity between conditions was then plotted in a heatmap. To estimate statistical significance between conditions a two-sample Student’s t-test (function ‘t.test’ from the stats R package) (two-side) was used and p-values were corrected with Bonferroni using the function ‘p.adjust’ from the stats R package.

#### Pseudotime trajectory analysis

A pseudotime trajectory was inferred to the combined dataset of neo P14 and adult eosinophils (*Il5*-Tg BM, blood, CO and SI) using the Slingshot (https://pubmed.ncbi.nlm.nih.gov/29914354/) (v2.10.0) algorithm. In short, a global lineage structure was identified on the annotated clusters by minimum spanning tree (MST) construction using the ‘getLineages’ function. After, pseudotime variables were inferred on a smooth lineage construct using the function ‘getCurves’. To compare trajectories between conditions the cellular distribution across pseudotime was visualised in a density plot. To analyse transcriptional differences between conditions over pseudotime the tradeSeq (Van den Berge et al., 2020 https://www.nature.com/articles/s41467-020-14766-3) (v1.16.0) and condiments (v1.10.0) (Rou de Bezieux et al, 2024 doi: 10.1038/s41467-024-44823-0) analysis approach was used. Therefore, a negative binomial generalized additive model (NB-GAM) was used to smooth gene expression of variable features (extracted with the function ‘VariableFeatures’ from the Seurat package) into the pseudotime lineage using the tradeSeq function ‘fitGAM’ for 5 knots, which represent points where smoothers are joined together. To then extract differential gene expression between conditions within the pseudotime lineage the function ‘conditionTest’ was run on smoothened data with default settings. Thereby Wald statistics were applied, and p-values were FDR corrected. Differences in gene expression over pseudotime were then plotted in line graphs using the ‘plotSmoothers’ function and heatmaps.

#### Analysis of gene expression similarities between conditions

This analysis was applied to compare the following conditions: *Il5-*Tg and WT eosinophils, *Il5-Tg* adult and neo P14 CO, neo P21 ΔEos^neo^ and WT^neo^ eosinophil. First, genes were removed with 0 counts. The overlap of the remaining genes was visualised in a Venn diagram using the R package ggVennDiagram^77,102^ (v1.5.2). The relationship of P21 samples was further analysed by a linear regression model using the ggplot2 extension ggpmisc (v0.6.1, https://github.com/aphalo/ggpmisc).

### Ligand-receptor (L-R) interaction prediction using CellPhoneDB

Eosinophils were extracted from the postnatal day 14 (P14) CD45^+^ colon dataset and merged with the P14 CD45^-^ colon WT and PHIL annotated dataset. This was then used as data for the python package CellPhoneDB^83^ (v5) using Python v3. The input file generation was done in R. As input files the gene count matrix per cell was used with converted gene symbols from mouse to human conversion with biomaRt^80,103^ (v2.58.2) together with the cell type annotation as the metadata file. For each condition (WT and PHIL) a separate analysis was conducted. The input files were then used to run CellPhoneDB in python using the ‘cpdb_statistical_analysis_method’ with default parameters. Thereby, an interaction score is calculated as the scaled product of the mean expression of ligand and receptor genes between different two cell type clusters. Their significance is then calculated using a null distribution of means by randomly permuting the cluster labels. The sum of adhesion-adhesion interactions between eosinophils and other CD45 negative cell types were calculated considering both directionalities of significant interactions (p-value ≤ 0.05).

## Bulk RNA Sequencing

### Experimental procedure

Bone marrow-derived eosinophils (BM-Eos) were isolated from 14-day-old or 8-week-old C57BL/6J mice. Cells were differentiated and purified by flow cytometry prior to RNA extraction.

Total RNA was extracted using the RNeasy Mini Kit, following the manufacturer’s protocol, including on-column DNase I digestion. RNA quality and integrity were assessed using the Agilent TapeStation system (Agilent Technologies).

RNA libraries were prepared using the TruSeq RNA Library Prep Kit (Illumina) and sequenced on an Illumina NovaSeq 6000 platform, generating ∼200 million single-end reads per sample with a read length of 100 bp. Read quality was assessed using FastQC (Babraham Institute).

#### Data analysis

Demultiplexing of raw BCL files was done using Bcl2fastq v2.20.0.433 (Illumina). FastQC was used to check the quality of reads. The reads were then aligned to the reference genome GRCm39 and their abundances were quantified using the Support Users for SHell script Integration (SUSHI) framework^78^ with the KallistoApp application. Within R (v4.3) for statistical testing between condition the edgeR^81^ (v4.0.16) workflow was applied. Genes with < 10 counts were removed (function ‘filterByExpr’) and then counts were normalised with Trimmed Mean of M-values (TMM) (function ‘calcNormFactors’). Dispersions were estimated with ‘estmateDisp’ using the design ∼group (AD vs. NEO) followed by a negative-binomial exact test with function ‘exactTest’ by using AD as a baseline. P-values were adjusted using the Benjamini-Hochberg method. At the end ensemble transcript IDs from resulting genes were converted to gene code IDs using the biomaRt package^80,103^ (v2.58.2).

### 16S rRNA amplicon sequencing

#### Sample collection and DNA extraction

For the PHIL time course and the P14 ΔEos^Neo^ and Eos^Mt-Cat^, 1 cm segments of proximal colon were collected, the luminal content was removed, and the tissue was weighed, snap-frozen and stored at −80°C. Caecal content was collected from 8-week-old mice of the adult ΔEos^Neo^ and processed in the same way. Microbial DNA was extracted using the QIAamp PowerFecal Pro DNA Kit (QIAGEN) according to the manufacturer’s instructions, and DNA concentration and purity were assessed using a NanoDrop spectrophotometer (Thermo Fisher Scientific).

#### Amplification and sequencing

For the PHIL time course and the P14 datasets, the full-length 16S rRNA gene (V1 to V9) was amplified using the barcoded primers 27F (5′- AGRGTTYGATYMTGGCTCAG-3′) and 1492R (5′- RGYTACCTTGTTACGACTT-3′), and SMRTbell libraries were sequenced on a PacBio platform (Novogene) to generate circular consensus (HiFi) reads. No-template controls were included and yielded negligible read numbers. For the adult dataset, the V3 to V4 region was amplified using the 341F_ill and 802R_ill primer set and libraries were sequenced on an Illumina MiSeq platform (v2 chemistry, 2 × 250 bp paired-end reads; Microsynth AG, Balgach, Switzerland). Demultiplexed reads with primers removed were returned by the respective provider.

#### Amplicon processing and taxonomic classification

Reads were processed with DADA2 in R, with each sequencing run denoised separately. Reads were quality filtered, amplicon sequence variants (ASVs) were inferred and chimeric sequences were removed. Taxonomy was assigned against the SILVA v138.2 reference database, and species-level assignments were refined by BLAST against the same database. ASVs of the two sequencing runs of the PHIL time course were matched by exact full-length sequence identity, and sequencing run was included as a covariate in the corresponding analyses.

#### Microbiota data analysis

Analyses were performed in R (v4.5.1) using phyloseq (v1.52). Non-bacterial ASVs, mitochondrial and chloroplast sequences and low-abundance ASVs were removed, and relative abundances were calculated from non-rarefied counts. For alpha diversity, samples were rarefied to the minimum sequencing depth of each dataset, and observed ASV richness, Shannon diversity and Simpson diversity were calculated. Beta diversity was assessed by Bray-Curtis dissimilarity, visualised by principal coordinates analysis (PCoA) and tested by permutational multivariate analysis of variance (PERMANOVA; adonis2, vegan v2.7, 999 permutations). The Bacillota/Bacteroidota ratio was calculated per sample from phylum-level relative abundances. Differential abundance between genotypes was tested with ANCOM-BC2 (v2.10) on non-rarefied counts with Benjamini-Hochberg correction, and taxa with q < 0.1 were considered differentially abundant. Microbiota time courses were modelled with linear models including age, genotype and their interaction, and genotypes were additionally compared at each age with two-tailed Wilcoxon rank-sum tests.

#### Bacterial load

Total bacterial load in the proximal colon of the PHIL time course was quantified by qPCR of the 16S rRNA gene using the universal primers UniF340 (5′- ACTCCTACGGGAGGCAGCAGT-3′) and UniR514 (5′- ATTACCGCGGCTGCTGGC-3′) and iQ SYBR Green Supermix (Bio-Rad) on a CFX384 Touch Real-Time PCR System (Bio-Rad), using the same DNA extracts as for sequencing. Absolute copy numbers were interpolated from a standard curve of the full-length Escherichia coli 16S rRNA gene and normalised to tissue weight (16S rRNA gene copies per mg tissue).

### Quantitative PCR with Reverse Transcription (qRT-PCR)

Total RNA was extracted using the RNeasy Mini Kit (QIAGEN), including on-column DNase I digestion, according to the manufacturer’s instructions. Complementary DNA (cDNA) was synthesized using Superscript III Reverse Transcriptase (Thermo Fisher Scientific). Quantitative PCR was performed on a CFX384 Touch Real-Time PCR System (Bio-Rad) using TaqMan Gene Expression Assays (Thermo Fisher Scientific). Assay identifiers are provided in the key resources table. Relative gene expression was normalised to Hprt.

Gene expression was normalised to Hprt, and relative expression levels were calculated using the 2ΔCt method.

### Flow Cytometry, Cell Sorting, and Counting

#### Cell surface staining

Single-cell suspensions were stained with eFluor 780 fixable viability dye (1:1,000) and fluorophore-conjugated antibodies in PBS for 30 min at 4°C. Unless otherwise indicated, antibodies were used at a dilution of 1:200, with anti-CD63 antibodies used at 1:150. Fc receptors were blocked using anti-CD16/CD32 antibodies, except when Fc receptor expression was assessed. All antibodies used in this study are listed in the key resources table.

Paired maternal and cord blood samples were stained 20 min at 4°C with anti-human CCR3 BV711 (5E8), CD45 AF700 (HI30), CD49d PE-Cy5 (9F10), CD54/ICAM-1 BV480 (HA58), CD62L PE (DREG-56), CD63 BV650 (H5C6), CD66b Pacific Blue (G10F5), CD184/CXCR4 APC-Cy7 (12G5) and Siglec-8 BV786 (837535). Dead cells were excluded with DAPI.

#### Intracellular staining

Following cell surface staining, cells were fixed and permeabilized using the Foxp3 Transcription Factor Staining Buffer Set according to the manufacturer’s instructions. Intracellular staining was performed for 50 min at 4°C using antibodies against FoxP3, RORγt, T-bet, or Ki-67, all were used at a 1:200 dilution.

#### Flow cytometry acquisition and analysis

Samples were acquired on a BD LSRFortessa flow cytometer using FACSDiva software or on a Cytek Aurora five-laser spectral flow cytometer using SpectroFlo software. Spectral unmixing was performed using SpectroFlo. Flow cytometry data were analysed using FlowJo software.

#### Absolute cell counting

Absolute cell numbers were determined using CountBright Absolute Counting Beads or volumetric acquisition, as appropriate. For bead-based counting, absolute cell numbers were calculated from the ratio of acquired cellular events to counting bead events, multiplied by the known number of beads added to each sample. Where applicable, cell counts were corrected for the fraction of the original cell suspension analysed. Absolute cell numbers were normalised to blood volume or tissue weight and expressed as cells per mL or cells per mg of tissue, respectively.

Reactive oxygen species (ROS) levels were assessed using the DCFDA ROS Assay Kit or mitoSOX according to the manufacturers’ protocols.

#### Gating strategy

Data were analysed with FlowJo (v10.8.0, BD Biosciences). Murine eosinophils were gated as live single CD45^+^ CD11b^+^ MHCII^−^ Siglec-F^+^ cells and expressed as frequency of live CD45^+^ cells or as cells per mg tissue. Colonic non-immune cells were gated as live single CD45^−^ cells and subdivided into endothelial (CD31^+^ EpCAM^−^), stromal (CD31^−^ EpCAM^−^) and epithelial (EpCAM^+^) cells. Human eosinophils were gated as single live (DAPI^−^) CD45^+^ CD66b^+^ cells with high side scatter that were CCR3^+^ CD49d^+^ Siglec-8^+^.

#### Fluorescence-activated cell sorting

Single-cell suspensions were stained with eFluor 780 fixable viability dye and fluorophore-conjugated antibodies against CD45, CD31, EpCAM, and CD140a (PDGFRα). Viable singlet cells were gated, and CD45^+^ haematopoietic cells were excluded. Epithelial cells were isolated as CD45^−^EpCAM^+^ cells, whereas stromal cells were defined as CD45^−^CD31^−^EpCAM^−^ cells and further separated into CD140a-high and CD140a-negative populations by fluorescence-activated cell sorting (BD FACSymphony^™^ S6 Cell Sorter).

#### Culture of mouse bone marrow-derived eosinophils

Bone marrow–derived eosinophils (BM-Eos) were generated from freshly isolated bone marrow cells seeded at a density of 1×10^6^ cells/mL in RPMI-1640 medium, supplemented with 20% heat-inactivated foetal bovine serum (FBS), 25 mM HEPES, 100 U/mL penicillin-streptomycin, 2 mM glutamine, 1× non-essential amino acids (NEAA), and 1 mM sodium pyruvate. Cells were cultured at 37°C in a humidified incubator with 5% CO_2_.

From day 0 to day 4, cultures were supplemented with 100 ng/mL mouse stem cell factor (SCF) and 100 ng/mL mouse FLT3 ligand (FLT3-L). From day 4 to day 13, differentiation was induced with 10 ng/mL recombinant mouse IL-5, as previously described.

Half the medium was replaced every other day, and cell density was adjusted to 1×10^6^ cells/mL. On day 8, cells were transferred to fresh flasks to remove adherent contaminants. On day 13, nonadherent cells were harvested, washed with PBS, and sorted for eosinophils.

Purity was assessed by flow cytometry, and eosinophil preparations routinely exceeded 95%.

### *C. rodentium* viability assay

Eosinophils were obtained from 14-day-old or 12-week-old male and female mice by one of the following methods: fluorescence-activated cell sorting (FACS) from the gastrointestinal tract (Il5-Tg mice), in vitro differentiation from bone marrow (C57BL/6J). Cells were washed in PBS and seeded in white flat-bottom 96-well plates (Corning) in antibiotic-free RPMI-1640 medium supplemented with 10% FBS and 10 ng/mL recombinant mouse IL-5.

A total of 1×10^8^ bioluminescent Citrobacter rodentium ICC180 bacteria (exponential phase, OD_600_ = 1.0–1.5) were added per well. Luminescence was measured at 10, 30, and 60 minutes using an Infinite 200 PRO plate reader (TECAN). Wells containing bacteria in medium without eosinophils served as controls (no Eos).

### Neonatal C. *rodentium* infection

P12 eosinophil-deficient ΔdblGATA1 mice and age-matched control mice from the same breeders were infected orally with the C. rodentium strain DBS100 (ATCC 51459, 5 × 10^7^ CFU in 50 μl PBS) and analysed 6 days after infection. Bacteria were grown overnight in LB media at 37 °C with shaking, pelleted by centrifugation and resuspended in sterile PBS. Body weight was monitored daily, and faecal pellets were collected, weighed, homogenised and plated on MacConkey agar to determine CFU per gram of faeces.

### NF-κB–SEAP and IL-8-Lucia Reporter Assay (HEK-Blue-Lucia™ TLR4 Cells)

HEK293 reporter cells stably expressing murine TLR4 and carrying NF-κB–SEAP and IL-8–Lucia reporters were cultured and stimulated according to the manufacturer’s protocol. Cells were seeded at 5×10^4^ cells per well in flat-bottom 96-well plates at ∼70-80% confluency.

Cells were stimulated with mouse serum samples for 20–24 hours. Supernatants were collected for analysis of reporter activity. IL-8–Lucia activity was quantified using QUANTI-Luc^™^ detection reagent. SEAP activity, reflecting NF-κB activation, was measured using QUANTI-Blue^™^ by reading optical density at 620 nm. Readouts were acquired on an Infinite 200 PRO microplate reader (TECAN).

### BM-Eos stimulation and functional assays

BM-Eos (200,000 per well) were left untreated or stimulated with 1% (v/v) heat-inactivated C. rodentium (bacteria in the logarithmic growth phase were heat inactivated at 80°C for 15 minutes) for 1.5 hours at 37°C to trigger EPX release. EPX was quantified in cell-free supernatants by sandwich ELISA as described above. For quantification of extracellular DNA, Sytox green (5 μM, Thermo Fisher Scientific) was added to 100 μl of cell-free supernatant that was then transferred to a white flat-bottom 96-well plate (Greiner). Fluorescence emission of DNA-bound Sytox green was measured an TECAN Infinite 200Pro instrument at 485 nm excitation and 527 nm emission. For ROS measurements, BM-Eos were stained with DCFDA (2 μM) in RPMI 1640 for 20 minutes at 37°C, or with MitoSOX Green (2 μM) in HBSS containing Mg^2+^ and Ca^2+^ for 15 minutes at 37°C, and analysed by flow cytometry.

### Enzyme-linked immunosorbent assay (ELISA)

Serum was isolated from whole blood collected in BD Microtainer tubes. Serum IgA levels were quantified using a mouse IgA ELISA kit, following the manufacturer’s instructions. Plates were coated overnight at 4°C before proceeding with the assay.

EPX was quantified in supernatants of BM-Eos cultures by sandwich ELISA using an anti-EPX capture antibody (clone MM25-429.1.1) and a biotinylated anti-EPX detection antibody (clone MM25-82.2.1), both provided by J. J. Lee, as described previously (Ochkur et al., 2012).

### Imaging

#### EdU labelling

For in vivo proliferation analysis, mice received a single intraperitoneal injection of EdU (5-ethynyl-2’-deoxyuridine, 900584, Sigma-Aldrich) at 50 mg per kg body weight, dissolved in sterile PBS. Injections were staggered between cages so that all mice were euthanized exactly 4 hours after injection. Colons were cut into 0.5 cm segments without opening the lumen, fixed in ROTI^®^Histofix (Carl Roth) for 4 hours at 4°C, washed in PBS and embedded in paraffin. Sections (2 to 3 μm) were deparaffinized and EdU incorporation was detected using the Click-iT^™^ Plus EdU Cell Proliferation Kit with Alexa Fluor 488 (Thermo Fisher Scientific) according to the manufacturer’s protocol. Nuclei were counterstained with Hoechst.

#### Immunofluorescence

A ∼1-cm fragment of mouse colon or small intestine, including luminal content, was dissected and fixed in ROTI^®^Histofix (Carl Roth) for 15 minutes at room temperature. Tissues were cryoprotected overnight at 4°C in 20% or 30% (w/v) sucrose in PBS, embedded in OCT compound using Tissue-Tek Cryomolds (Sakura), and stored at −80°C. Serial 10 μm cryosections (2–3 per slide) were collected onto Superfrost Plus slides (Thermo Fisher Scientific), using spleen sections as orientation controls. Slides were air-dried, rinsed in PBS, and blocked for 1 h at room temperature in PBS containing 5% BSA, 5% goat serum, and 0.1% Triton X-100.

Primary antibody incubation was performed overnight at 4°C in blocking buffer using the following antibodies: rat anti-mouse Siglec-F (1:100), mouse anti-EPX (1:200). After three washes in PBST (PBS + 0.1% Tween-20), secondary antibodies were applied for 1.5 h at room temperature: Alexa Fluor 594-conjugated goat anti-rat, Alexa Fluor 488-conjugated goat anti-mouse (all 1:500 in blocking buffer). Nuclei were counterstained with DAPI (1 μg/mL), and slides were mounted using ProLong Diamond Antifade Mountant (Thermo Fisher Scientific).

Images were acquired using a Leica Stellaris 5 inverted confocal microscope with a 40× HC PL APO CS2 oil-immersion or HC APO W Corr CS2 water-immersion objectives (at 0.75× zoom) or a Leica SP8 confocal microscope with a 63× HC PL APO CS2 oil-immersion or 20× HC PL APO CS2 (at 1.00-1.25× zoom) objectives.

#### Tricellulin and occludin immunofluorescence

For tricellulin and occludin staining, freshly isolated colon tissue was embedded in OCT compound, frozen in liquid nitrogen and stored at −80°C. Cryosections were fixed in 4% paraformaldehyde for 15 minutes, permeabilized with 0.5% Triton X-100 for 7 minutes and blocked for 30 minutes in 5% BSA in TBST (20 mM Tris, 500 mM NaCl, 0.1% Tween-20 in ddH_2_O, pH 7.3). Primary antibody incubation was performed overnight at 4°C using the following antibodies: rabbit anti-tricellulin (1:600) and mouse anti-occludin (1:200). After washing, secondary antibodies were applied together with DAPI for 1.5 h at room temperature: Alexa Fluor 488-conjugated goat anti-rabbit and Alexa Fluor 594-conjugated goat anti-mouse (all 1:500). Images were acquired using a Zeiss LSM 780 confocal microscope (Carl Zeiss) with excitation wavelengths of 405, 488 and 594 nm.

#### Eosinophil localisation

Images were processed using LAS X (Leica Microsystems, v1.4.28433.6) and ImageJ (NIH, v1.54i). Eosinophils were manually defined as double-positive cells for Siglec-F and EPX. Crypt base and villus tip regions were annotated manually in ImageJ, and eosinophil density was quantified as the number of double-positive cells per mm^2^ within each ROI. A villus-to-base eosinophil ratio was calculated per image and averaged across 1–3 representative sections per anatomical location (proximal/mid colon; jejunum/ileum) and per mouse (n = 3 per group).

#### EdU quantification

One to four non-overlapping fields (median three) were imaged per mouse and analysed in QuPath. In each image, the following were annotated manually: the mucosa, as an area; the crypt base, as a line; individual crypts sectioned along their full longitudinal axis from base to opening, as areas. Nuclei were segmented with StarDist (Schmidt et al., 2018). Nuclei were classified as EdU+ using an intensity threshold set relative to the median EdU intensity of each image. The percentage of EdU+ cells was calculated as the number of EdU+ nuclei divided by the total number of nuclei in the mucosa or in each crypt. Crypt height was defined as the largest distance of the crypt outline from the crypt base line. Values from all images and crypts (one to twelve crypts, median six) were averaged per mouse. Images were analysed blinded to genotype.

#### Tricellulin signal quantification

Tricellulin signal was quantified on maximum intensity projections of confocal z-stacks using Fiji (ImageJ). Regions of interest (ROIs) were drawn manually, with 2 to 10 ROIs per mouse. Pixel intensities within ROIs were binned relative to the maximum intensity, and the percentage of ROI area with signal intensity ≥75% was calculated per image and averaged per mouse. Images were analysed blinded to genotype.

#### Collagen I/III Histology

Mid-colon segments with fecal content were fixed overnight in methacarn (60% methanol, 30% chloroform, 10% acetic acid), washed thrice in 70% ethanol, and stored in 70% ethanol until paraffin embedding. Sections (2 µm thick) were mounted on Superfrost Plus slides, dried at 60°C for 5 minutes, deparaffinized (xylene, followed by descending ethanol gradients), and subjected to antigen retrieval in EDTA buffer (pH 9.0) using a pressure cooker (20 minutes at 98°C).

Slides were incubated overnight at 4°C with rabbit polyclonal antibodies against Collagen I/III (both 1:400 in Dako Antibody Diluent). After washing (Dako Wash Buffer), detection was performed on an automated stainer (Dako Autostainer Link 48): endogenous peroxidase was blocked for 10 minutes, followed by incubation with EnVision+ HRP-conjugated goat anti-rabbit secondary antibody and DAB+ chromogen.

Slides were rinsed in water, briefly counterstained (2 sec) in Gill’s hematoxylin (Carl Roth), dehydrated through ascending ethanol series, and cleared in xylene.

Whole-slide images were acquired using a NanoZoomer 2.0-HT slide scanner (Hamamatsu) and analysed in QuPath. The entire colonic tissue (including mucosa, submucosa, and muscularis) was annotated using the magic wand tool, excluding luminal content, artifacts (tissue tears, debris) and lymphoid aggregates. A pixel classifier based on an artificial neural network was trained at high resolution (0.35 µm/pixel) on representative ROIs. After visual validation of the classification, the classifier was applied to all annotations, and collagen deposition was expressed as the percentage of collagen-positive area within the tissue (collagen area / (collagen area + negative area) × 100). Images were analysed blinded to genotype.

#### Colon Sirius red staining

For collagen visualization, 2 µm paraffin-embedded mid-colon sections were deparaffinized, rehydrated through graded ethanol, and stained with Sirius Red solution (0.1% Direct Red 80 in saturated picric acid) for 1 h at room temperature. Slides were then rinsed in 0.5% acetic acid, dehydrated in ascending ethanol series, cleared in xylene, and mounted with a resinous medium. Collagen fibres appeared red under brightfield and birefringent under polarized light. Quantification was performed in QuPath using the same workflow as for collagen I/III immunohistochemistry, with a separately trained pixel classifier and expressed as the percentage of Sirius Red-positive area within the annotated tissue.

#### Freeze-fracture electron microscopy (FFEM)

Colon tissue from P14 WT and PHIL mice was fixed with 2% phosphate-buffered glutaraldehyde, frozen in liquid nitrogen-cooled Isceon Mo29, fractured at −100°C and shadowed with platinum and carbon in a vacuum evaporator (Denton DV-502, Denton Vacuum). Replicas were treated with sodium hypochlorite, mounted on copper grids and examined using a Zeiss 902A electron microscope (Carl Zeiss) equipped with an iTEM Veleta digital camera (Olympus).

Tight junction (TJ) morphology was analysed on blinded FFEM images acquired at 51,000× magnification using a custom semi-automated image analysis workflow. Structural features were manually annotated, while morphometric parameters, including strand number, meshwork depth, branching, aberrant strands and strand appearance, were calculated automatically. TJ regions were evaluated only when an apical and a contra-apical strand could be clearly identified. Meshwork depth was defined as the distance between these strands, and the number of horizontal strands was determined at 100 nm intervals along sampling lines oriented perpendicular to the apical TJ strand. Strand discontinuities larger than 20 nm within the compact meshwork were defined as breaks. Branching points were expressed per µm of horizontally oriented strand length, and strand appearance was classified as predominantly continuous or particle-type. In total, 49 P14 WT and 33 P14 PHIL images were analysed (536 and 357 sampling lines, respectively) from 5-6 mice per group.

#### Transmission electron microscopy (TEM) of BM-Eos

BM-Eos were fixed with 2.5% glutaraldehyde in 0.1 M sodium cacodylate buffer (pH 7.35) and processed at the Centre for Microscopy and Image Analysis, University of Zurich. Cells were post-fixed in 1% osmium tetroxide, contrasted with 1% uranyl acetate, embedded in 2% low melting point agar, dehydrated in a graded ethanol series and propylene oxide, and embedded in Epon/Araldite (Merck & Cie).

Ultrathin sections (70 nm) were cut on an Artos 3D ultramicrotome (Leica Microsystems), collected on Luxel one slot grids and stained with Reynolds lead citrate. Sections were imaged on a Talos 120 transmission electron microscope at an acceleration voltage of 120 kV using a Ceta digital camera and the Maps software package (Thermo Fisher Scientific).

Electron micrographs were evaluated for morphological features of eosinophil immaturity and maturity as previously described (refs: doi: 10.3389/fcell.2022.836755 ; Melo et al., 2022: ISBN 978-0-12-813755-0 https://shop.elsevier.com/books/eosinophil-ultrastructure/melo/978-0-12-813755-0). Only cells showing the entire cell profile, nucleus and plasma membrane were analysed (200 cells per group from independent cultures). For each cell, the total number and proportion of specific granules, their maturation stage (immature type I, SGI; intermediate type II, SGII; late crystallized type III, SGIII), nuclear morphology (lobulation, chromatin and nucleolus) and the content of endoplasmic reticulum, mitochondria and Golgi complex were evaluated. Cells were classified as precursors or as early, middle or late eosinophils. The SGI/SGII ratio was calculated per cell and log2 transformed. Quantitative analyses were performed in Fiji (ImageJ, NIH).

#### Lung Histological Assessment

Lungs were fixed by inflation and immersion in ROTI®Histofix (Carl Roth) overnight, followed by paraffin embedding. Sections were stained with hematoxylin and eosin (H&E) and Periodic Acid–Schiff (PAS) to assess bronchial inflammation and goblet cell metaplasia.

#### Liver Histology

Livers were collected at the study endpoint and fixed in ROTI®Histofix (Carl Roth) for ∼48 hours, then paraffin-embedded. Sections (2–3 μm) were stained with hematoxylin and eosin (H&E) for general histological evaluation by the Veterinary Laboratory at the University of Zurich.

### Serum Biochemistry (AST, ALT, Cholesterol)

Blood was collected by cardiac puncture and centrifuged immediately to isolate serum. Serum samples were aliquoted and analysed by the Veterinary Laboratory at the University of Zurich. Aspartate aminotransferase (AST), alanine aminotransferase (ALT), and cholesterol levels were measured using a Cobas 6000 clinical chemistry analyser (Roche Diagnostics), following the manufacturer’s protocol.

### Western blot

Whole colons (approximately 20 mg) were homogenised in 200 µL cold RIPA buffer supplemented with protease inhibitors (cOmplete EDTA-free, Roche), incubated on ice for 30 minutes and centrifuged at maximum speed for 15 minutes at 4°C. Protein concentration in the supernatant was determined by BCA assay (Thermo Fisher Scientific). Samples were adjusted to 20 µg protein per 25 µL in Laemmli buffer and denatured for 5 minutes at 70°C. Proteins (20 µg per lane) were separated by 12.5% SDS-PAGE and transferred onto PVDF membranes (PerkinElmer). Membranes were blocked in 1% polyvinylpyrrolidone (PVP-40, Sigma-Aldrich) and 0.05% Tween-20. Primary antibody incubation was performed overnight using the following antibodies: rabbit anti-claudin-1, rabbit anti-claudin-2, rabbit anti-claudin-3, mouse anti-claudin-4, rabbit anti-claudin-7, rabbit anti-claudin-8, rabbit anti-claudin-12, rabbit anti-claudin-15, rabbit anti-occludin, rabbit anti-tricellulin, rabbit anti-angulin-1/LSR, rabbit anti-angulin-2/ILDR1, rabbit anti-ZO-1, rabbit anti-MARVELD3, goat anti-JAM-A and rabbit anti-EpCAM (all 1:1000), and mouse anti-β-actin (1:10,000). Secondary antibodies were applied for 1.5 h: peroxidase-conjugated goat anti-rabbit and goat anti-mouse (both 1:10,000). Signals were detected with SuperSignal West Pico PLUS (Thermo Fisher Scientific) on a Fusion FX7 imaging system (Vilber). Densitometric analysis was performed and values were normalised to β-actin of the respective blot.

### Statistical analysis

Statistical tests and sample sizes are indicated in the figure legends. Flow cytometry time courses were analysed by one-way ANOVA followed by Dunnett’s multiple comparisons test against adults (single-step adjustment); trends were displayed for visualization only by locally estimated scatterplot smoothing (LOESS; degree 1, span 0.6). Comparisons between two groups were performed using two-tailed unpaired Student’s t-tests or Mann-Whitney tests, and paired human samples were compared using two-tailed paired t-tests. qRT-PCR time courses were analysed using multiple unpaired t-tests. For TEM, frequencies of developmental stages and granule categories were compared using two-tailed Fisher’s exact tests, and SGI/SGII ratios using two-tailed Mann-Whitney tests. For FFEM, image-level data were compared using Welch’s t-test when both groups showed no evidence against normality (Shapiro-Wilk test) and the Mann-Whitney U test otherwise, with Holm correction for multiple planned comparisons; categorical data were analysed using Fisher’s exact or χ^2^ tests, as appropriate. Statistical methods for sequencing data are described in the respective sections. p < 0.05 was considered significant. Analyses were performed in R and GraphPad Prism.

### Graphical Illustrations

Schematics of experimental workflows were created using a licensed version of Biorender.com.

## Acknowledgments

This work was supported by the Swiss National Science Foundation (SNSF) through an Eccellenza Professorial Fellowship (PCEFP3_187021) and a Consolidator Grant (TMCG-3_213857), the Olga Mayenfisch Foundation and the Foundation for Research in Science and the Humanities at the University of Zurich, all awarded to I.C.A., and by an SNSF-ISF project grant to I.C.A. and A.M. (310030L_242937). We thank C. Akdis for insightful discussions and ideas; D. Raju, J. Richetto, S. Suhner, and M. Catelani for technical support and helpful input; E. A. Jacobsen and the Mayo Clinic for providing PHIL and Eo-Cre mice. We also thank Anja Kipar and the Tierspital at the University of Zurich for their support. We gratefully acknowledge the assistance of the Functional Genomics Centre Zurich and the Laboratory Animal Services Centre (LASC) of the University of Zurich. We acknowledge the Center for Microscopy and Image Analysis, University of Zurich, for access to imaging equipment and for their assistance and technical support in performing electron microscopy experiments.

## Author contributions

IGP, KH, DC and ICA conceptualized the study and wrote the manuscript. IGP, KH, DC, GDL, MR, AG, JK, VHN, YW, JMG, SH, SS, SA, ER, MM, HF, AM and SK performed experiments. KH performed computational analyses. SK, OS, AM, AM, HF, RCNM, ES, HX, CM, MG, SM and BB provided critical resources and materials. ICA conceived and supervised the project. All authors reviewed and approved the final manuscript.

## Data availability

Data available upon request. The analysis code used for this study can be found in the GitHub repository: https://github.com/Arnold-Lab-UZH/Neonatal_eosinophils.

## Declaration of generative AI and AI-assisted technologies in the writing process

During the preparation of this work, the authors used ChatGPT (OpenAI) and Claude (Anthropic) to improve the readability and language of the manuscript. The authors reviewed and edited the content as needed and take full responsibility for the content of the published article.

