## Supplementary Figures for "Neonatal eosinophils orchestrate intestinal barrier maturation and long-term immune homeostasis"

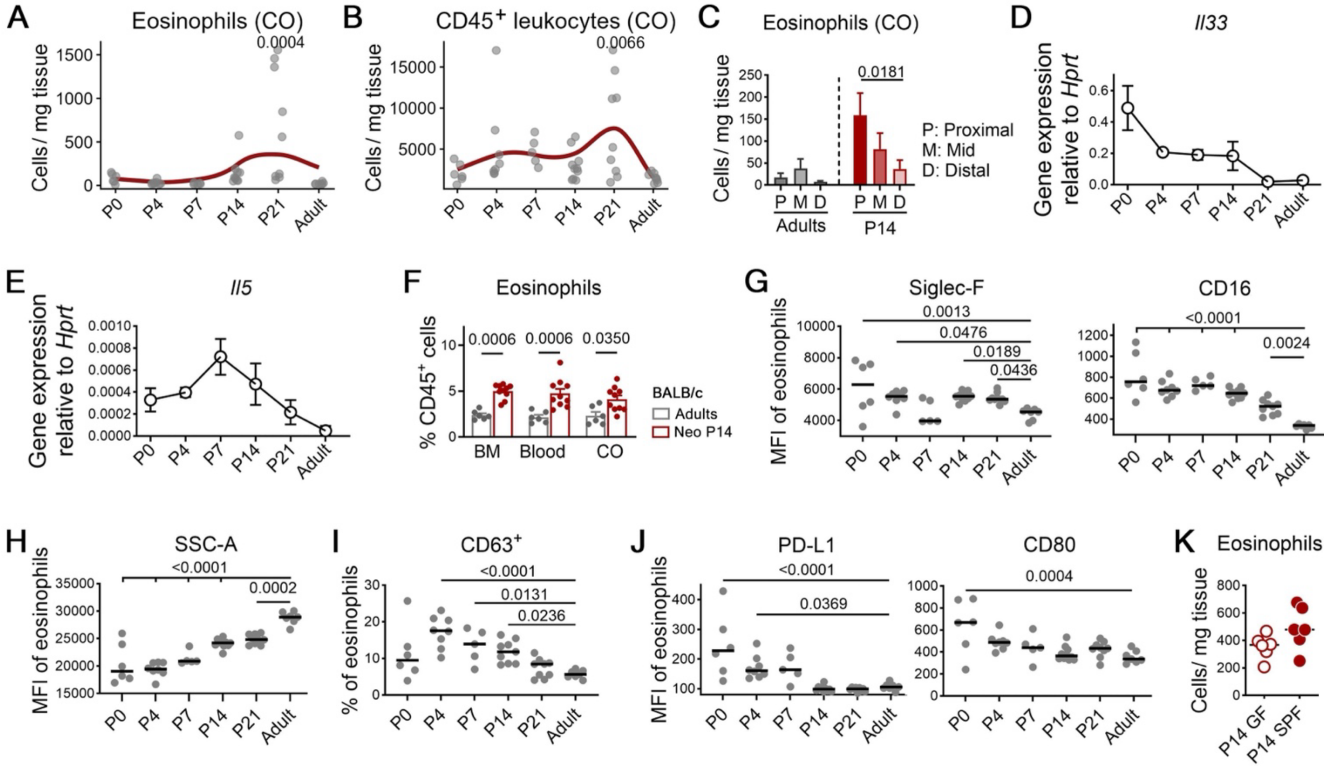


**Figure S1, related to Figure 1: A postnatal wave of phenotypically distinct eosinophils accumulates in the developing colon.** (A, B) Counts of eosinophils (A) and $CD45^+$ leukocytes (B) per mg tissue in the colon (CO) of naïve B6 mice at the indicated timepoints after birth (n=5 to 10 mice per timepoint). (C) Eosinophil counts per mg tissue in the proximal (P), mid (M) and distal (D) CO of 8-week-old (adults) and postnatal day 14 (P14) mice (n=3 per group). (D, E) Expression of *Il33* (D) and *Il5* (E) normalised to *Hprt* in whole CO tissue at the indicated timepoints after birth (n=5 to 10 mice per timepoint). (F) Frequency of eosinophils among live $CD45^+$ cells in the bone marrow (BM), blood and CO of adult and P14 BALB/c mice (adults n=6, P14 n=10). (G-J) Mean fluorescence intensity (MFI) of Siglec-F and CD16 (G), side scatter (SSC-A) (H), frequency of $CD63^+$ cells (I) and MFI of PD-L1 and CD80 (J) of CO eosinophils at the indicated timepoints after birth (n=5 to 9 mice per timepoint). (K) Eosinophil counts per mg CO tissue in germ free (GF) and specific pathogen free (SPF) P14 mice (n=6 per group). Data are presented as medians (G-K) and as mean ± SEM (C-F). Lines in (A, B) represent a LOESS fit through individual data points. Statistical analysis: one-way ANOVA (A-C, G-J) with Dunnett’s multiple comparisons test against adults and two-tailed unpaired Student’s t-test (F, K). (A,B, G-J) Data are representative of two-three independent experiments.

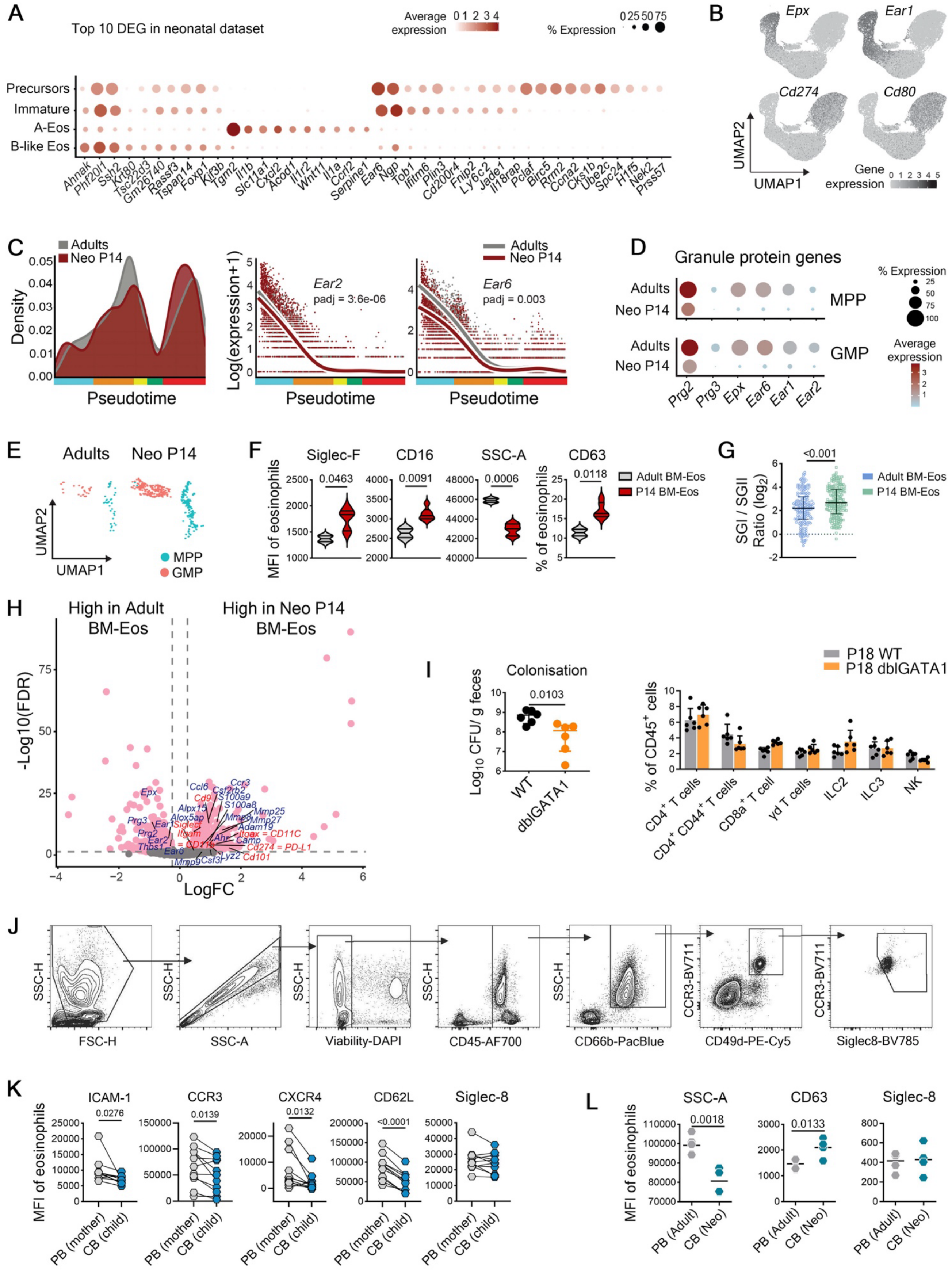


**Figure S2, related to Figure 2: Neonatal eosinophils retain a distinct developmental program associated with reduced cytotoxicity.** (A) Dot plot of the top 10 differentially expressed genes (DEGs) per eosinophil subset in the neonatal dataset. Colour indicates average expression and dot size the percentage of expressing cells. (B) UMAP feature plots showing the expression of *Epx*, *Ear1*, *Cd274* (PD-L1) and *Cd80*. (C) Density plot of adult and postnatal day 14 (P14) eosinophils along pseudotime (left) and expression of *Ear2* and *Ear6* along pseudotime shown with line plots (right). (D) Dot plot showing the expression of granule protein genes in multipotent progenitors (MPP) and granulocyte/monocyte progenitors (GMP) from adult and P14 bone marrow (BM). (E) UMAP of MPP and GMP from adult and P14 BM. (A-E) *Il5*-transgenic (*Il5*-tg) mice (adults n=3, P14 n=6). (F) MFI of Siglec-F, CD16 and side scatter (SSC-A), and frequency of $CD63^+$ cells among BM-derived eosinophils (BM-Eos) from adult and P14 mice. (G) Ratio of type I to type II specific granules (SGI/SGII, log2) per cell, quantified from transmission electron microscopy (TEM) images of adult and P14 BM-Eos. n=200 cells per group from n=3 adults and n=7 P14 mice. (H) Volcano plot of DEGs between adult and P14 BM-Eos by bulk RNA sequencing. Selected genes involved in granule proteins, tissue remodelling and antimicrobial activity are shown in blue and surface markers in red (n=3 per group). (I) *C. rodentium* burden in faeces (left), and frequency of the indicated immune cell populations among $CD45^+$ cells in the colon (right) of P18 WT and dblGATA1 mice, 6 days after infection (n=6 per group). (J) Gating strategy for human eosinophils from paired maternal PB and neonatal CB, identified as single live ($DAPI^-$) $CD45^+$ $CD66b^+$ SSC-A high $CCR3^+$ $CD49d^+$ $Siglec\text{-}8^+$ cells. (K) MFI of ICAM-1, CCR3, CXCR4, CD62L and Siglec-8 of eosinophils from paired maternal peripheral blood (PB) and neonatal cord blood (CB) (n=11 pairs). (L) MFI of SSC-A, CD63 and Siglec-8 of eosinophils from adult PB and neonatal CB ((PB n=5 and CB n=4)). Data are presented as medians (F, L, I left) and as median with interquartile range (G) and mean ± SEM (I right). (C) Colour bar indicates eosinophil subtypes ordered along the trajectory. Statistical analysis: Wald test and FDR correction of p values (padj) (C), two-tailed unpaired Student’s t-test (F, I left, L), two-tailed Mann-Whitney test (G), edgeR exact test (negative binomial) with Benjamini-Hochberg correction of p values (H), two-way ANOVA with Šídák's multiple comparisons test (I right) and paired t test (K).

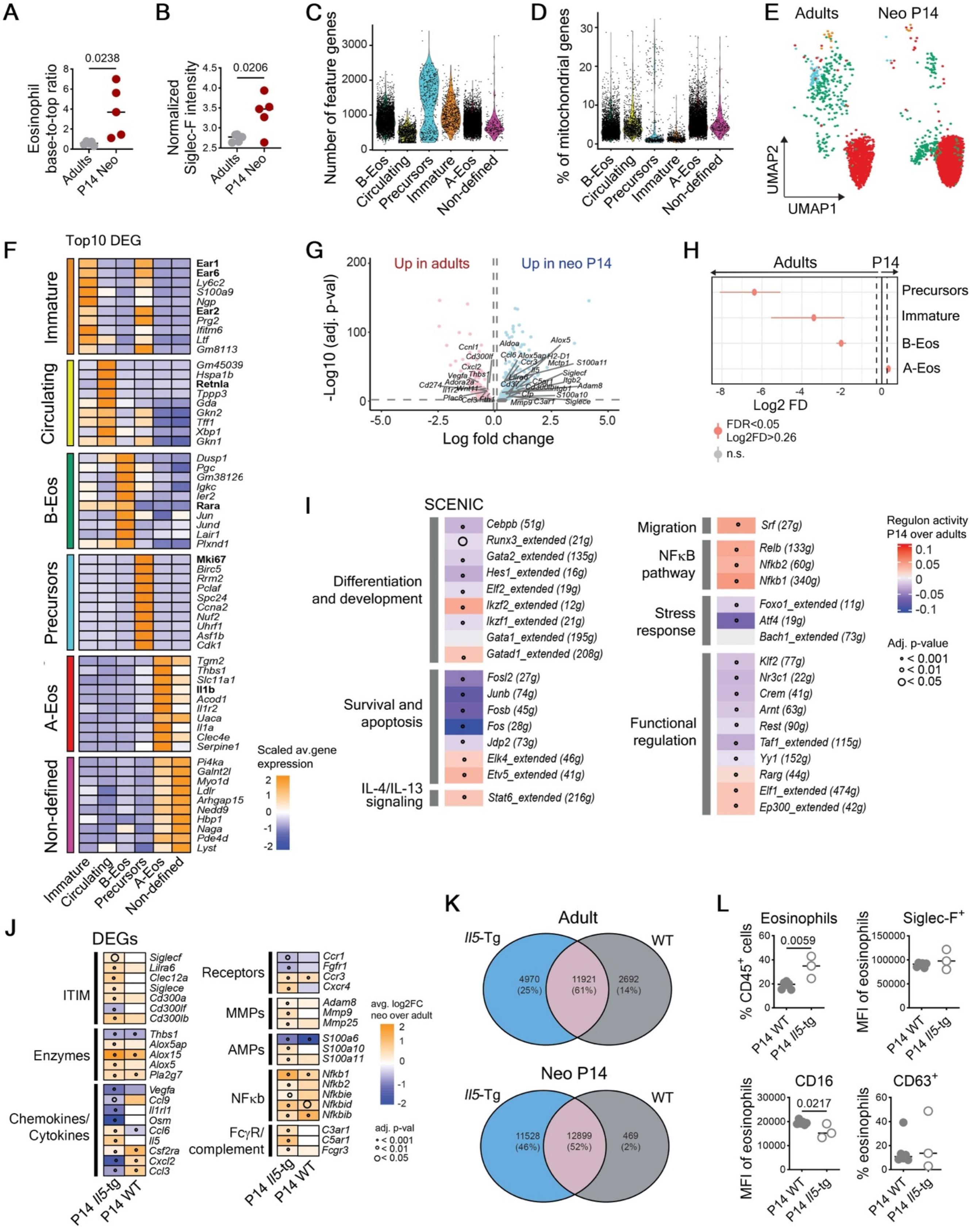



**Figure S3, related to Figure 3: Neonatal colonic eosinophils occupy distinct spatial niches and express tissue-remodeling programs.** (A) Density of $\text{Siglec-F}^+$ $EPX^+$ eosinophils per $mm^2$ in the CO of 8-week-old (adults) and postnatal day 14 (P14) mice. (B) Ratio of eosinophils located in the villi relative to the crypt base in adult and P14 CO. (A, B) n=5 per group (C, D) Number of detected feature genes (C) and percentage of mitochondrial genes

(D) per cell in each eosinophil cluster. (E) UMAP of integrated eosinophil transcriptomes split by adult and P14 samples. (F) Heatmap of the scaled average expression of the top 10 significantly differentially expressed genes (DEGs) per eosinophil cluster. (G) Volcano plot of DEGs between adult and P14 colonic eosinophils. (H) Point-range plot of the log2 fold difference (Log2FD) in eosinophil subset proportions between adult and P14 mice. (I) Heatmap of SCENIC regulon activity in P14 over adult colonic eosinophils, grouped by function. The number of target genes per regulon is shown in brackets. (J) Heatmap showing the avg. log2FC (neonatal over adult) of selected DEGs in *Il5*-tg and wild type (WT) P14 eosinophils, grouped by function. (K) Venn diagrams showing the number of genes detected in *Il5*-tg and WT eosinophils from adult (top) and P14 (bottom) mice. (L) Flow cytometry of P14 WT vs *Il5*-tg colonic eosinophils (WT=6; *Il5*-tg n=3). (C-K) *Il5*-tg mice (adults n = pool of 3, P14 n = pool of 6). Data are presented as violin plots violin plots with individual values; lines indicate median and quartiles (A, B). Dot size indicates the adjusted p value (I, J). Statistical analysis: two-tailed unpaired Student’s t-test (A, B), non-parametric Wilcoxon rank sum test with Bonferroni correction (F, G, J), permutation test with Benjamini-Hochberg (FDR) adjusted p values (H), and two sample Student’s t-test (two-sided) with Bonferroni correction of p-values (I). (A, B) Data are representative of two independent experiments.

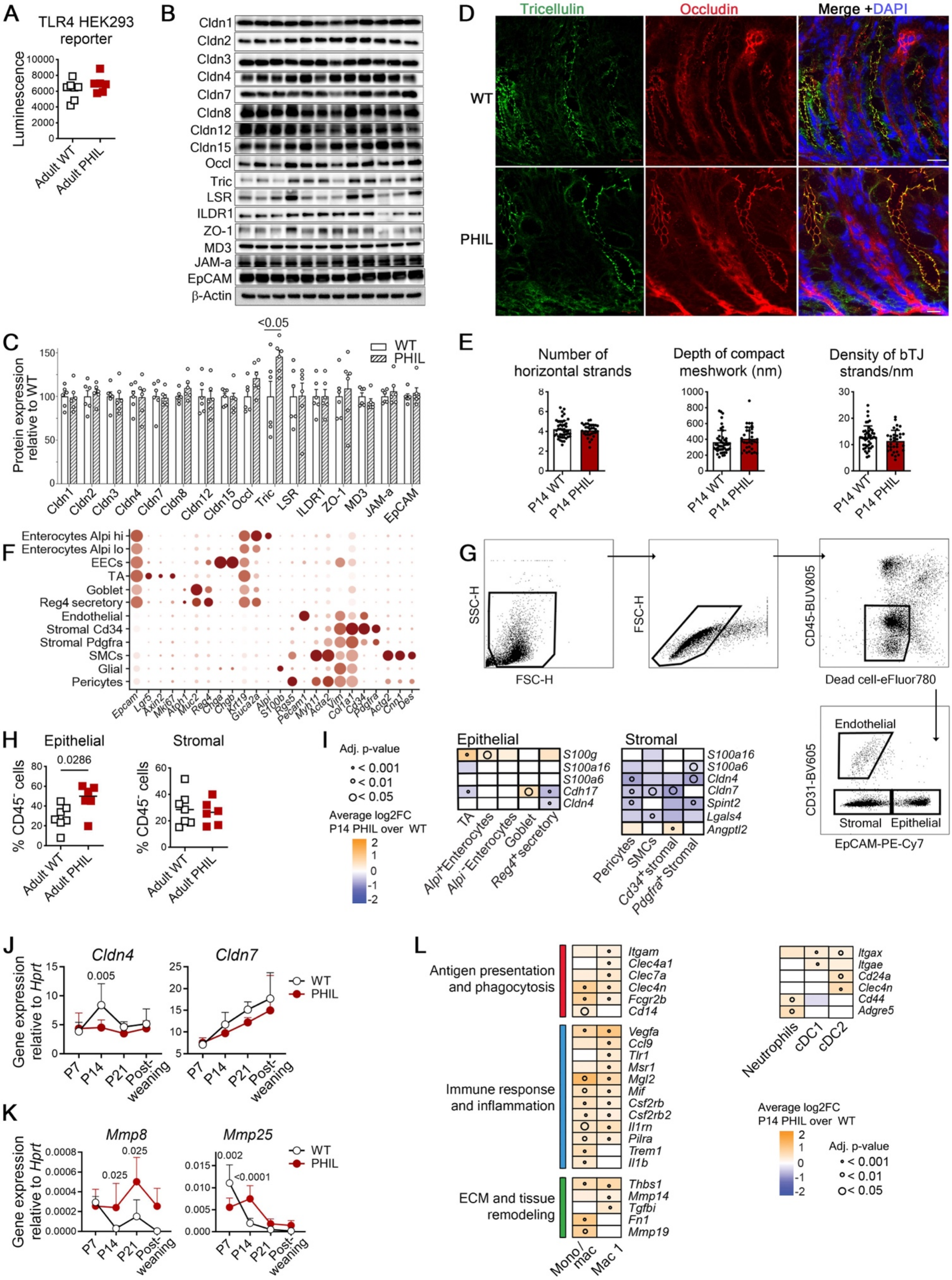

A
TLR4 HEK293 reporter
Luminescence
10000
8000
6000
4000
2000
0
Adult WT
Adult PHIL
B
Cldn1
Cldn2
Cldn3
Cldn4
Cldn7
Cldn8
Cldn12
Cldn15
Occl
Tric
LSR
ILDR1
ZO-1
MD3
JAM-a
EpCAM
β-Actin
C
Protein expression relative to WT
150
100
50
0
<0.05
WT
PHIL
Cldn1
Cldn2
Cldn3
Cldn4
Cldn7
Cldn8
Cldn12
Cldn15
Occl
Tric
LSR
ILDR1
ZO-1
MD3
JAM-a
EpCAM
D
Tricellulin
Occludin
Merge +DAPI
WT
PHIL
E
Number of horizontal strands
8
6
4
2
0
P14 WT
P14 PHIL
Depth of compact meshwork (nm)
1000
800
600
400
200
0
P14 WT
P14 PHIL
Density of bTJ strands/nm
30
20
10
0
P14 WT
P14 PHIL
F
Enterocytes Alpi hi
Enterocytes Alpi lo
EECs
TA
Goblet
Reg4 secretory
Endothelial
Stromal Cd34
Stromal Pdgfra
SMCs
Glial
Pericytes
Epcam
Lgr5
Axin2
Mki67
Atoh1
Muc2
Reg4
Chga
Chgb
Krt19
Guca2a
Alpi
S100b
Rgs5
Pecam1
Myh11
Acta2
Vim
Col1a1
Cd34
Pdgfra
Actg2
Cnn1
Des
G
SSC-H
FSC-H
FSC-H
CD45-BUV805
Dead cell-eFluor780
Endothelial
CD31-BV605
Stromal
Epithelial
EpCAM-PE-Cy7
H
Epithelial
% CD45$^-$ cells
0.0286
80
60
40
20
0
Adult WT
Adult PHIL
Stromal
% CD45$^-$ cells
60
40
20
0
Adult WT
Adult PHIL
I
Adj. p-value
< 0.001
< 0.01
< 0.05
Average log2FC P14 PHIL over WT
2
1
0
-1
-2
Epithelial
S100g
S100a16
S100a6
Cdh17
Cldn4
TA
Alpi$^+$Enterocytes
Alpi$^-$Enterocytes
Goblet
Reg4$^+$secretory
Stromal
S100a16
S100a6
Cldn4
Cldn7
Spint2
Lgals4
Angptl2
Pericytes
SMCs
Cd34$^+$stromal
Pdgfra$^+$Stromal
J
Gene expression relative to Hprt
Cldn4
15
10
5
0
0.005
P7
P14
P21
Post-weaning
Cldn7
25
20
15
10
5
P7
P14
P21
Post-weaning
WT
PHIL
K
Gene expression relative to Hprt
Mmp8
0.0008
0.0006
0.0004
0.0002
0.0000
0.025
0.025
P7
P14
P21
Post-weaning
Mmp25
0.015
0.010
0.005
0.000
0.002
<0.0001
P7
P14
P21
Post-weaning
WT
PHIL
L
Antigen presentation and phagocytosis
Itgam
Clec4a1
Clec7a
Clec4n
Fcgr2b
Cd14
Immune response and inflammation
Vegfa
Ccl9
Tlr1
Msr1
Mgl2
Mif
Csf2rb
Csf2rb2
Il1rn
Pilra
Trem1
Il1b
ECM and tissue remodeling
Thbs1
Mmp14
Tgfbi
Fn1
Mmp19
Mono/mac
Mac 1
Itgax
Itgae
Cd24a
Clec4n
Cd44
Adgre5
Neutrophils
cDC1
cDC2
Average log2FC P14 PHIL over WT
2
1
0
-1
-2
Adj. p-value
< 0.001
< 0.01
< 0.05

**Figure S4, related to Figure 4: Neonatal eosinophils support intestinal barrier maturation and tight junction organization.** (A) HEK-Blue-Lucia™ mTLR4 reporter cell activation (quantified by luciferase activity in the supernatant using QUANTI-Luc™) by serum from adult WT and PHIL mice (n=6 per group). (B) Western blot of tight junction (TJ) proteins in whole colon (CO) lysates from P14 WT and PHIL mice: claudin 1, 2, 3, 4, 7, 8, 12 and 15 (Cldn), occludin (Occl), tricellulin (Tric), lipolysis-stimulated lipoprotein receptor (LSR), immunoglobulin-like domain-containing receptor 1 (ILDR1), zonula occludens 1 (ZO-1), MARVELD3 (MD3), junctional adhesion molecule A (JAM-A), EpCAM and β-actin. (C) Densitometric quantification of (B), normalised to β-actin of the respective blot and expressed relative to WT (WT n=6, PHIL n=6). (D) Representative immunofluorescence (IF) images of tricellulin (green), occludin (red) and DAPI (blue) in P14 WT and PHIL CO. Scale bars: 10 μm. (E) FFEM quantification of the number of horizontal TJ strands (from 100 nm sampling lines), depth of the compact TJ meshwork (nm) and density of bTJ strands in P14 WT and PHIL colonic epithelium. Each symbol represents one TJ network (WT n=49, PHIL n=33 images from 6 mice per group. (F) Dot plot of marker gene expression across annotated CD45-negative cell types from P14 CO. Colour indicates average expression and dot size the percentage of expressing cells. (G) Gating strategy for CO endothelial ($CD31^{+}$ $EpCAM^{-}$), stromal ($CD31^{-}$ $EpCAM^{-}$) and epithelial ($CD31^{-}EpCAM^{+}$) cells. (H) Frequency of epithelial and stromal cells among $CD45^{-}$ CO cells in adult WT and PHIL mice (n=6-7 per group). (I) Heatmap of the average log2 fold change (avg. log2FC) of selected genes in P14 PHIL over WT epithelial (left) and stromal (right) cell types. Dot size indicates the adjusted p value. (J, K) Expression of *Cldn4* and *Cldn7* (J) and *Mmp8* and *Mmp25* (K) normalised to *Hprt* in whole CO tissue from WT and PHIL mice at the indicated timepoints (n=5-13 per group). (L) Heatmap of the avg. log2FC of selected genes in P14 PHIL over WT colonic myeloid populations grouped by function. Dot size indicates the adjusted p value. Mono/mac: monocytes/macrophages, Mac1: macrophages 1. Data are presented as medians (A, H), as mean ± SEM (C, E, J, K). Statistical analysis: two-tailed unpaired Student’s t-test (A, C, H); Welch’s t-test or Mann-Whitney U test with Holm correction (E); multiple unpaired t-tests (J, K); and non-parametric Wilcoxon rank sum test with Bonferroni correction (I, L).

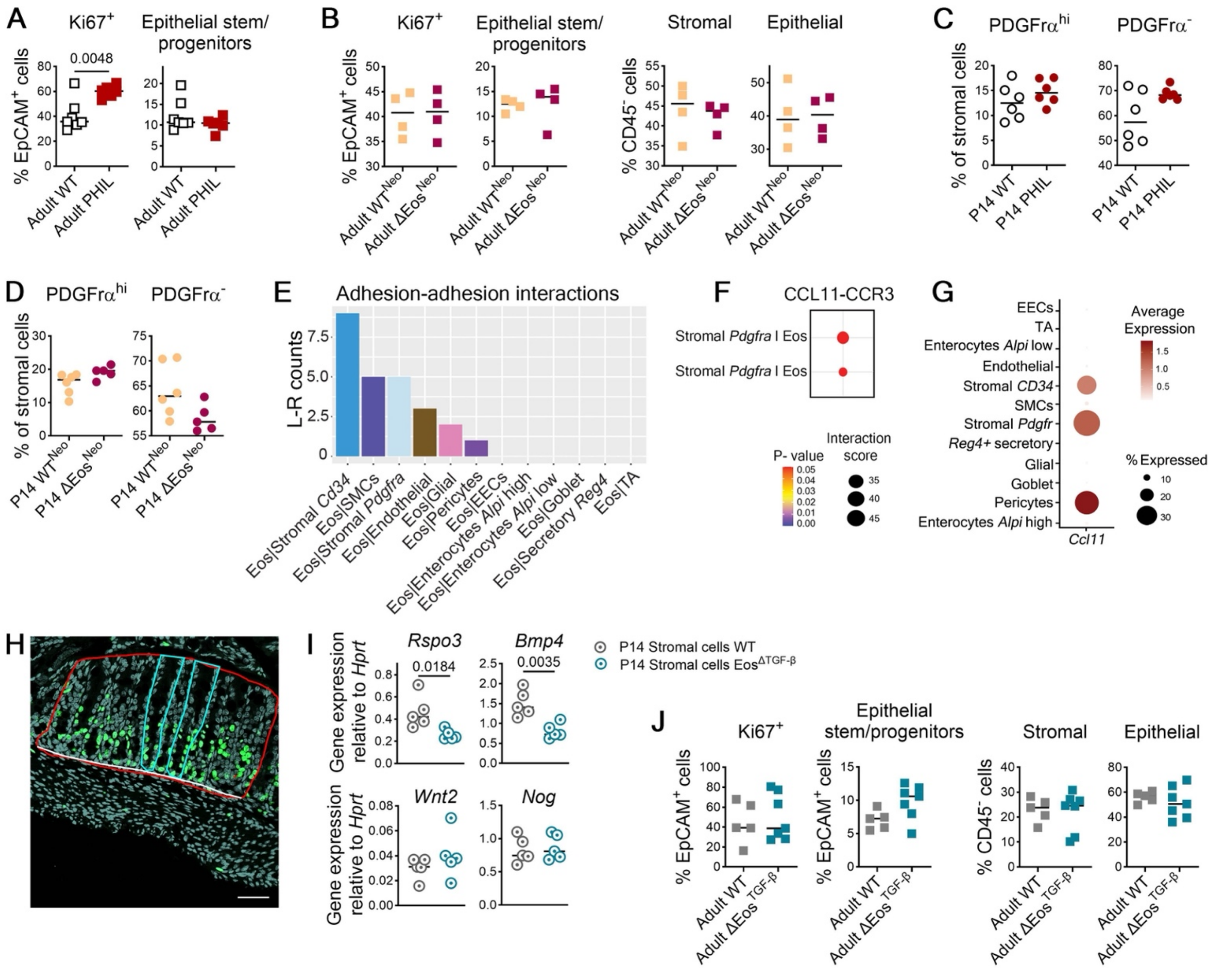



**Figure S5, related to Figure 5: Eosinophil-derived TGF-β1 supports epithelial proliferation and stromal-epithelial communication.** (A) Frequency of $Ki67^+$ cells and of $CD44^{hi}$ epithelial stem/progenitor cells among $EpCAM^+$ CO cells in adult WT and PHIL mice (WT=7; PHIL=6). (B) Frequency of $Ki67^+$ cells and of $CD44^{hi}$ epithelial stem/progenitor cells among $EpCAM^+$ cells, and of stromal and epithelial cells among $CD45^-$ cells, in the CO of adult $WT^{Neo}$ and $ΔEos^{Neo}$ mice (n=4 per group). (C, D) Frequency of $PDGFRα^{hi}$ and $PDGFRα^-$ cells among CO stromal cells ($CD45^-CD31^-EpCAM^-$) in P14 WT and PHIL mice (C) (n=6 per group) and in P14 $WT^{Neo}$ and $ΔEos^{Neo}$ mice (D) ($WT^{Neo}$ n=6 , $ΔEos^{Neo}$ n=5). (E) Number of significantly predicted adhesion-adhesion ligand-receptor (L-R) pairs between eosinophils (Eos) and the indicated CD45 negative CO cell populations considering both directionalities from P14 WT. (F) Predicted CCL11-CCR3 interaction between stromal $Pdgfra^+$ stromal cells and eosinophils from P14 WT CO. Dot size indicates the interaction score and colour the p value. (G) Dot plot of *Ccl11* expression across CO CD45 negative cell populations. Colour indicates average expression and dot size the percentage of expressing cells. (J) Representative confocal image of EdU incorporation (green) and Hoechst (grey) illustrating the quantification strategy: mucosal area (red), crypt base (white), lumen region (yellow) and individual crypts (cyan). Scale bar: 50 μm. (K) Expression of *Rspo3*, *Bmp4*, *Wnt2* and *Nog* normalised to *Hprt* in sorted CO stromal cells from P14 WT and $ΔEos^{TGF-β}$ mice (n=5 per group). (L) Frequency of $Ki67^+$ cells and of $CD44^{hi}$ epithelial stem/progenitor cells among $EpCAM^+$ cells, and of stromal and epithelial cells among $CD45^-$ cells, in the CO of adult WT and $ΔEos^{TGF-β}$ mice (L) (n=5-7 per group). Data are presented as medians. Statistical analysis: two-tailed unpaired Student's t-test (A to D, K, L); and permutation test (E, F). (B-D) Data are representative of two independent experiments.

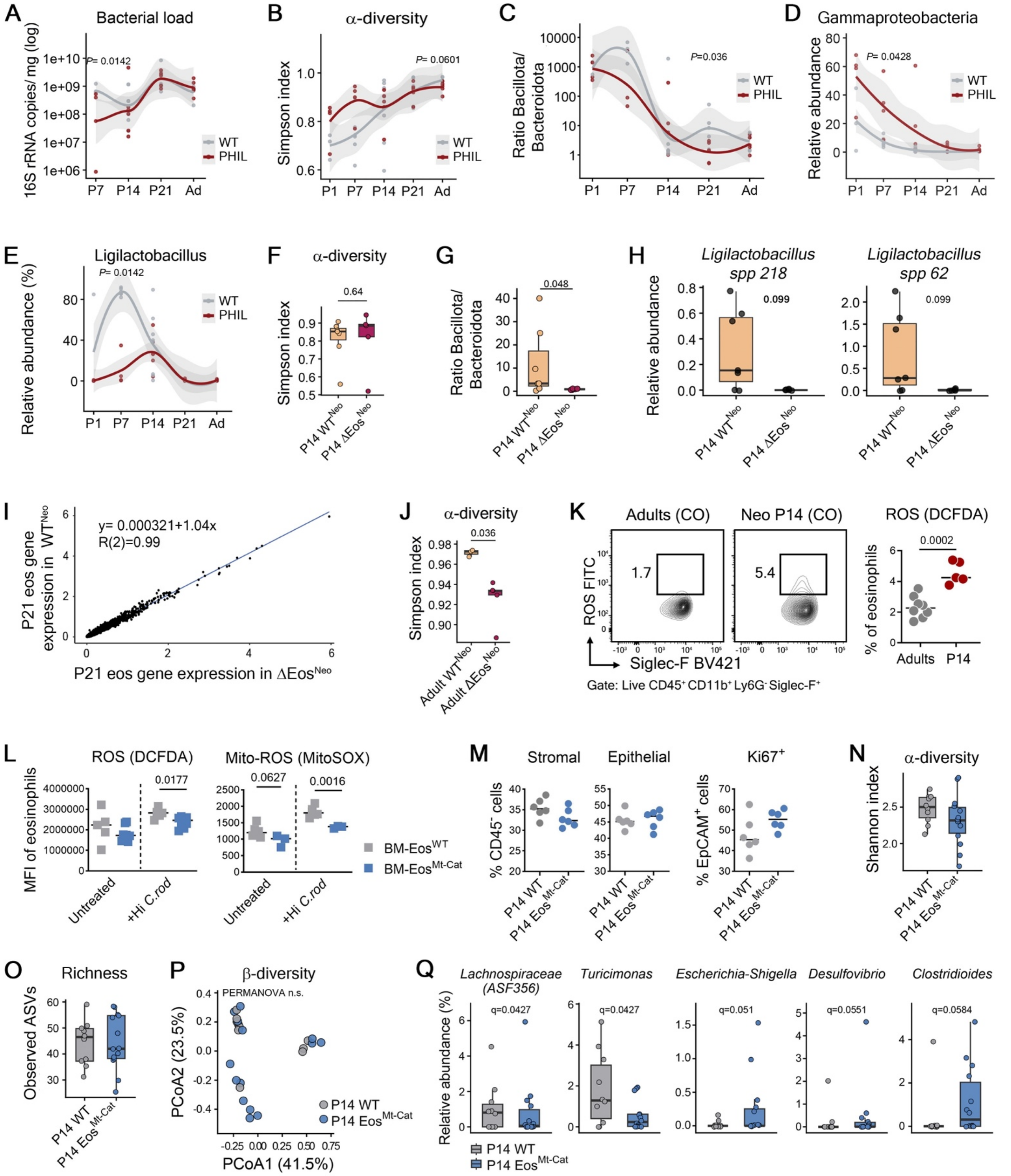



**Figure S6, related to Figure 6: Early-life eosinophil deficiency results in lasting microbial dysbiosis and immune alterations.** (A) Bacterial load in the proximal colon (CO) of wild type (WT) and eosinophil-deficient (PHIL) mice at postnatal day (P) 7, P14, P21 and in adults (Ad), quantified by 16S rRNA gene qPCR and expressed as gene copies per mg tissue (log scale). (B) Simpson diversity index of the CO microbiota of WT and PHIL mice from P1 to adulthood. (C) Bacillota to Bacteroidota ratio in the same samples. (D, E) Relative abundance of Gammaproteobacteria (D) and of *Ligilactobacillus* (E) in the same samples. (A to E) n=3 to 8 per group and timepoint. (F, G) Simpson diversity index (F) and Bacillota to Bacteroidota ratio (G) of the CO microbiota of P14 $WT^{Neo}$ and $\Delta Eos^{Neo}$ littermates. (H) Relative abundance of *Ligilactobacillus* ASV218 and ASV62 in the same samples. (F to H) $WT^{Neo}$ n=7, $\Delta Eos^{Neo}$ n=5. (I) Linear regression of gene expression in P21 colonic eosinophils of $WT^{Neo}$ and $\Delta Eos^{Neo}$ mice. All genes with counts > 0 were considered ($WT^{Neo}$ n=4 mice, $\Delta Eos^{Neo}$ n=pool of 4). (J) Simpson diversity index of the caecal microbiota of 8-week-old $WT^{Neo}$ and $\Delta Eos^{Neo}$ mice ($WT^{Neo}$ n=3, $\Delta Eos^{Neo}$ n=5). (K) Representative flow cytometry plots of ROS (DCFDA) in colonic eosinophils of adult and P14 mice, gated on live $CD45^+$ $CD11b^+$ $Ly6G^-$ $Siglec\text{-}F^+$ cells, and frequency of $ROS^+$ eosinophils (adults n=8, P14 n=5). (L) Intracellular ROS (DCFDA; left) and mitochondrial ROS (MitoSOX; right) in adult BM-Eos from WT ($BM\text{-}Eos^{WT}$) and eosinophil-specific mitochondrial catalase ($BM\text{-}Eos^{Mt\text{-}Cat}$) mice, left untreated or stimulated with 1% heat-inactivated *C. rodentium* (Hi *C. Rod*), measured by flow cytometry (n=3-8 per group). (M) Frequency of stromal and epithelial cells among $CD45^-$ cells and of $Ki67^+$ cells among $EpCAM^+$ cells in the CO of P14 WT and $Eos^{Mt\text{-}Cat}$ mice (n=6 per group). (N to P) Shannon diversity index (N), observed ASVs (O) and PCoA of Bray-Curtis dissimilarities (P) of the CO microbiota of P14 WT and $Eos^{Mt\text{-}Cat}$ mice (WT n=10 mice, $Eos^{Mt\text{-}Cat}$ n=14). (Q) Relative abundance of the indicated genera in the same samples. Lines in (A to E) represent a locally estimated scatterplot smoothing (LOESS) fit with the 95% confidence interval; dots represent individual mice. Box plots show the median and interquartile range, with whiskers extending to the most extreme value within 1.5× the interquartile range; dots represent individual mice. Statistical analysis: linear models with age, genotype and their interaction, and two-tailed Wilcoxon rank-sum tests at each timepoint (A to E), two-tailed Wilcoxon rank-sum test (F, G, J, M to O), ANCOM-BC2 with Benjamini-Hochberg correction (H, Q; taxa with $q < 0.1$ were considered differentially abundant), PERMANOVA (P) and two-tailed unpaired Student’s t-test (K, L).

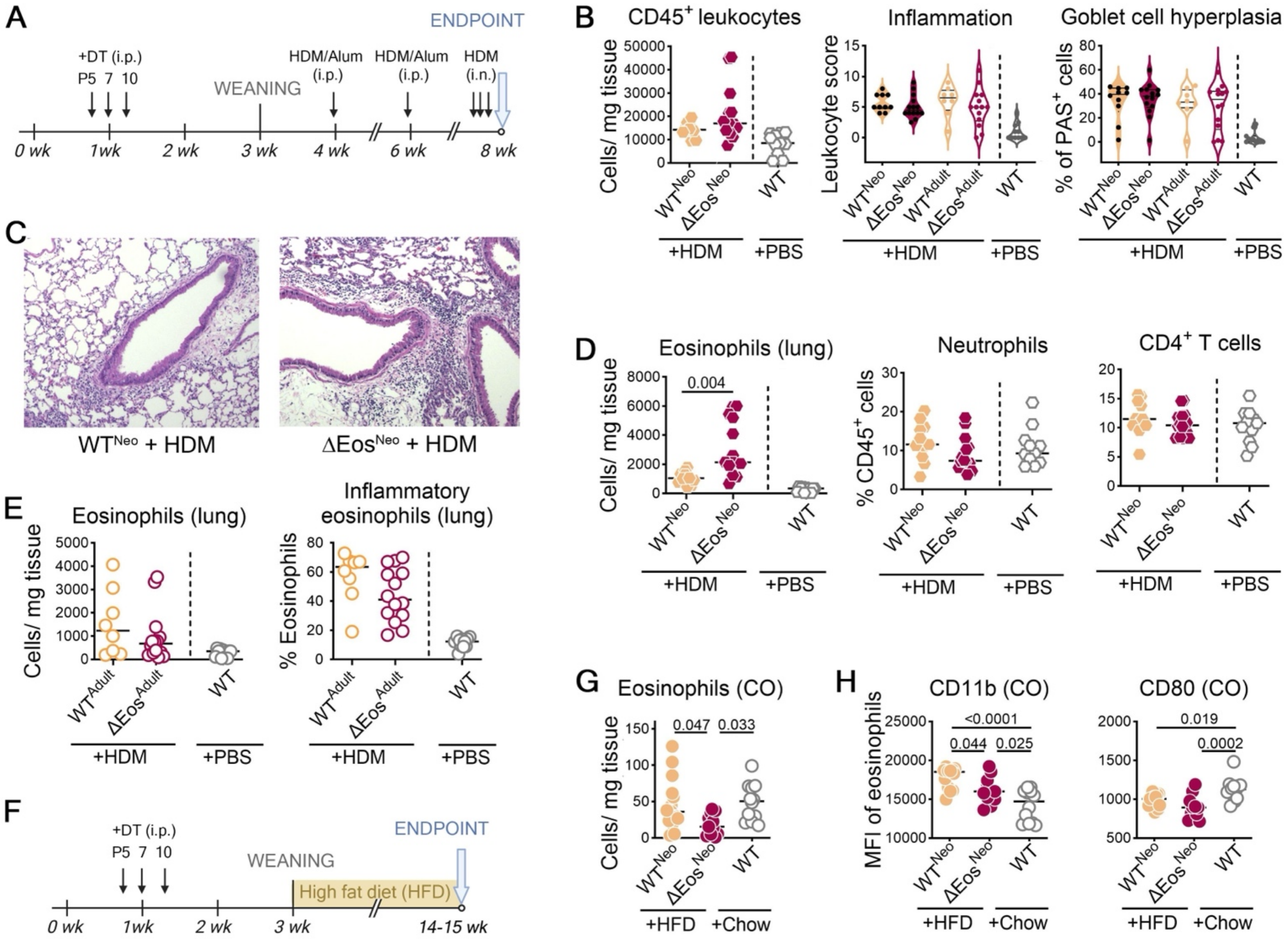



**Figure S7, related to Figure 7: Neonatal eosinophil depletion enhances adult eosinophilic airway responses and HFD-induced liver injury.** (A) Scheme of the diphtheria toxin (DT) treatment timeline. Mice expressing the DT receptor in eosinophils (ΔEos$^{Neo}$, *Epx*-Cre$^+$ × iDTR$^{fl/fl}$) and Cre-negative littermates (WT$^{Neo}$) received DT at postnatal days 5, 7 and 10, were weaned, sensitised with HDM and alum and challenged intranasally with HDM. (B) Number of leukocytes per mg of lung (left), histopathological quantification of leukocyte tissue infiltration (middle) and goblet cell hyperplasia assessed by Periodic acid-Schiff (PAS) staining (right). (C) Representative H&E staining of lung tissue from WT$^{Neo}$ and ΔEos$^{Neo}$ mice challenged with HDM and from WT mice challenged with PBS. (D) Number of eosinophils per mg of lung of WT$^{Neo}$ and ΔEos$^{Neo}$ mice challenged with HDM or with PBS. (left) Frequency of neutrophils (middle) and CD4$^+$ T cells in the lung of WT$^{Neo}$ and ΔEos$^{Neo}$ mice challenged with HDM or with PBS. (E) Number of eosinophils per mg tissue and frequency of inflammatory eosinophils in the lung of DT-treated 8-week-old WT$^{Adult}$ and ΔEos$^{Adult}$ mice challenged with HDM or with PBS (B, D, E) WT$^{Neo}$ n=10, ΔEos$^{Neo}$ n=13, WT n=8, WT$^{Adult}$ n=8, ΔEos$^{Adult}$ n=14, WT n=11**.** (F) Scheme of the DT treatment timeline. WT$^{Neo}$ and ΔEos$^{Neo}$ mice received DT at postnatal days 5, 7 and 10, were weaned and fed a high fat diet (HFD) or chow for 12 to 13 weeks before the endpoint. (G) Number of CO eosinophils per mg tissue from HFD-fed or chow-fed WT$^{Neo}$ and ΔEos$^{Neo}$ mice. (H) MFI of CD11b, CD80 of CO eosinophils from HFD-fed or chow-fed WT$^{Neo}$ and ΔEos$^{Neo}$ mice. (G, H) HFD (WT$^{Neo}$ n=15, ΔEos$^{Neo}$ n=12), chow (WT n=12)**.** Data are presented as medians (B, D, E, F, H, I) and as mean ± SEM (B). Statistical analysis: one-way ANOVA (B, D, E, F, H, I) with Tukey’s post hoc test. Data pooled from two independent experiments.
