## Supplementary Table for "Neonatal eosinophils orchestrate intestinal barrier maturation and long-term immune homeostasis"

### Supplementary Table S1. Statistics of the microbiota analyses

| Dataset | Response | Model | Term | Estimate | F | P value | R2 | q value | n (reference / comparison) | Median (reference / comparison) | Mean (reference / comparison) |
|---|---|---|---|---|---|---|---|---|---|---|---|
| **A. PHIL time course (P1 to adult): alpha diversity, linear models** | | | | | | | | | | | |
| PHIL time course | Observed ASVs (log) | lm: response ~ age x genotype | (Intercept) | 1.188 | | 4.29E-19 | 0.719 | | | | |
| PHIL time course | Observed ASVs (log) | lm: response ~ age x genotype | age | 0.043 | | 4.96E-12 | 0.719 | | | | |
| PHIL time course | Observed ASVs (log) | lm: response ~ age x genotype | genotype (PHIL) | 0.144 | | 0.220 | 0.719 | | | | |
| PHIL time course | Observed ASVs (log) | lm: response ~ age x genotype | age x genotype | -0.016 | | 0.017 | 0.719 | | | | |
| PHIL time course | Shannon | lm: response ~ age x genotype | (Intercept) | 1.257 | | 2.98E-06 | 0.645 | | | | |
| PHIL time course | Shannon | lm: response ~ age x genotype | age | 0.113 | | 1.17E-10 | 0.645 | | | | |
| PHIL time course | Shannon | lm: response ~ age x genotype | genotype (PHIL) | 0.763 | | 0.028 | 0.645 | | | | |
| PHIL time course | Shannon | lm: response ~ age x genotype | age x genotype | -0.057 | | 0.005 | 0.645 | | | | |
| PHIL time course | Simpson | lm: response ~ age x genotype | (Intercept) | 0.688 | | 2.16E-27 | 0.510 | | | | |
| PHIL time course | Simpson | lm: response ~ age x genotype | age | 0.011 | | 1.47E-07 | 0.510 | | | | |
| PHIL time course | Simpson | lm: response ~ age x genotype | genotype (PHIL) | 0.125 | | 0.005 | 0.510 | | | | |
| PHIL time course | Simpson | lm: response ~ age x genotype | age x genotype | -0.006 | | 0.018 | 0.510 | | | | |
| **B. PHIL time course: beta diversity, PERMANOVA on Bray-Curtis dissimilarities** | | | | | | | | | | | |
| PHIL time course | Bray-Curtis | PERMANOVA: ~ batch + age x genotype | batch | | 6.29 | 0.001 | 0.093 | | | | |
| PHIL time course | Bray-Curtis | PERMANOVA: ~ batch + age x genotype | age | | 9.55 | 0.001 | 0.141 | | | | |
| PHIL time course | Bray-Curtis | PERMANOVA: ~ batch + age x genotype | genotype | | 3.32 | 0.002 | 0.049 | | | | |
| PHIL time course | Bray-Curtis | PERMANOVA: ~ batch + age x genotype | age x genotype | | 2.51 | 0.008 | 0.037 | | | | |
| PHIL time course | Bray-Curtis | PERMANOVA per age: ~ genotype | P1 | | 2.42 | 0.143 | 0.326 | | 3 / 4 | | |
| PHIL time course | Bray-Curtis | PERMANOVA per age: ~ genotype | P7 | | 4.49 | 0.021 | 0.359 | | 6 / 4 | | |
| PHIL time course | Bray-Curtis | PERMANOVA per age: ~ genotype | P14 | | 1.66 | 0.082 | 0.122 | | 8 / 6 | | |
| PHIL time course | Bray-Curtis | PERMANOVA per age: ~ genotype | P21 | | 2.23 | 0.120 | 0.218 | | 5 / 5 | | |
| PHIL time course | Bray-Curtis | PERMANOVA per age: ~ genotype | Ad | | 0.99 | 0.458 | 0.110 | | 5 / 5 | | |
| **C. PHIL time course: taxon relative abundance, linear models** | | | | | | | | | | | |
| PHIL time course | Bacillota (%) | lm: response ~ age x genotype | (Intercept) | 80.047 | | 9.30E-15 | 0.218 | | | | |
| PHIL time course | Bacillota (%) | lm: response ~ age x genotype | age | -0.504 | | 0.235 | 0.218 | | | | |
| PHIL time course | Bacillota (%) | lm: response ~ age x genotype | genotype (PHIL) | -29.000 | | 0.007 | 0.218 | | | | |
| PHIL time course | Bacillota (%) | lm: response ~ age x genotype | age x genotype | 0.761 | | 0.201 | 0.218 | | | | |
| PHIL time course | Bacteroidota (%) | lm: response ~ age x genotype | (Intercept) | 3.283 | | 0.585 | 0.307 | | | | |
| PHIL time course | Bacteroidota (%) | lm: response ~ age x genotype | age | 0.881 | | 0.014 | 0.307 | | | | |
| PHIL time course | Bacteroidota (%) | lm: response ~ age x genotype | genotype (PHIL) | -3.080 | | 0.718 | 0.307 | | | | |
| PHIL time course | Bacteroidota (%) | lm: response ~ age x genotype | age x genotype | 0.394 | | 0.423 | 0.307 | | | | |
| PHIL time course | Gammaproteobacteria (%) | lm: response ~ age x genotype | (Intercept) | 13.674 | | 0.007 | 0.587 | | | | |
| PHIL time course | Gammaproteobacteria (%) | lm: response ~ age x genotype | age | -0.605 | | 0.037 | 0.587 | | | | |
| PHIL time course | Gammaproteobacteria (%) | lm: response ~ age x genotype | genotype (PHIL) | 33.475 | | 1.33E-05 | 0.587 | | | | |
| PHIL time course | Gammaproteobacteria (%) | lm: response ~ age x genotype | age x genotype | -1.276 | | 0.002 | 0.587 | | | | |
| PHIL time course | Ligilactobacillus (%) | lm: response ~ age x genotype | (Intercept) | 74.256 | | 8.86E-10 | 0.430 | | | | |

| | | | | | | | |
|---|---|---|---|---|---|---|---|
| PHIL time course | Ligilactobacillus (%) | lm: response ~ age x genotype | age | -2.748 | 1.34E-05 | 0.430 | |
| PHIL time course | Ligilactobacillus (%) | lm: response ~ age x genotype | genotype (PHIL) | -61.855 | 4.85E-05 | 0.430 | |
| PHIL time course | Ligilactobacillus (%) | lm: response ~ age x genotype | age x genotype | 2.532 | 0.003 | 0.430 | |
| PHIL time course | Bacillota / Bacteroidota ratio (log | lm: response ~ age x genotype | (Intercept) | 3.070 | 3.55E-09 | 0.527 | |
| PHIL time course | Bacillota / Bacteroidota ratio (log | lm: response ~ age x genotype | age | -0.108 | 2.46E-05 | 0.527 | |
| PHIL time course | Bacillota / Bacteroidota ratio (log | lm: response ~ age x genotype | genotype (PHIL) | -0.350 | 0.535 | 0.527 | |
| PHIL time course | Bacillota / Bacteroidota ratio (log | lm: response ~ age x genotype | age x genotype | 0.004 | 0.892 | 0.527 | |
| **D. PHIL time course (P7 to adult): bacterial load, linear model** | | | | | | | |
| PHIL time course | 16S rRNA copies/mg (log) | lm: response ~ age x genotype | (Intercept) | 8.532 | 1.04E-26 | 0.251 | |
| PHIL time course | 16S rRNA copies/mg (log) | lm: response ~ age x genotype | age | 0.013 | 0.486 | 0.251 | |
| PHIL time course | 16S rRNA copies/mg (log) | lm: response ~ age x genotype | genotype (PHIL) | -1.204 | 0.021 | 0.251 | |
| PHIL time course | 16S rRNA copies/mg (log) | lm: response ~ age x genotype | age x genotype | 0.055 | 0.045 | 0.251 | |
| **E. PHIL time course: per age comparisons (PHIL vs WT), Wilcoxon rank sum** | | | | | | | |
| PHIL time course | Observed ASVs | Wilcoxon rank sum | P1 | | 0.368 | | 3 / 4 |
| PHIL time course | Observed ASVs | Wilcoxon rank sum | P7 | | 0.032 | | 6 / 4 |
| PHIL time course | Observed ASVs | Wilcoxon rank sum | P14 | | 0.175 | | 8 / 6 |
| PHIL time course | Observed ASVs | Wilcoxon rank sum | P21 | | 0.296 | | 5 / 5 |
| PHIL time course | Observed ASVs | Wilcoxon rank sum | Ad | | 0.144 | | 5 / 5 |
| PHIL time course | Shannon | Wilcoxon rank sum | P1 | | 0.216 | | 3 / 4 |
| PHIL time course | Shannon | Wilcoxon rank sum | P7 | | 0.025 | | 6 / 4 |
| PHIL time course | Shannon | Wilcoxon rank sum | P14 | | 0.333 | | 8 / 6 |
| PHIL time course | Shannon | Wilcoxon rank sum | P21 | | 0.531 | | 5 / 5 |
| PHIL time course | Shannon | Wilcoxon rank sum | Ad | | 0.095 | | 5 / 5 |
| PHIL time course | Simpson | Wilcoxon rank sum | P1 | | 0.216 | | 3 / 4 |
| PHIL time course | Simpson | Wilcoxon rank sum | P7 | | 0.043 | | 6 / 4 |
| PHIL time course | Simpson | Wilcoxon rank sum | P14 | | 0.747 | | 8 / 6 |
| PHIL time course | Simpson | Wilcoxon rank sum | P21 | | 0.676 | | 5 / 5 |
| PHIL time course | Simpson | Wilcoxon rank sum | Ad | | 0.060 | | 5 / 5 |
| PHIL time course | Bacillota / Bacteroidota ratio | Wilcoxon rank sum | P1 | | 0.817 | | 2 / 4 |
| PHIL time course | Bacillota / Bacteroidota ratio | Wilcoxon rank sum | P7 | | 0.112 | | 4 / 3 |
| PHIL time course | Bacillota / Bacteroidota ratio | Wilcoxon rank sum | P14 | | 0.949 | | 8 / 6 |
| PHIL time course | Bacillota / Bacteroidota ratio | Wilcoxon rank sum | P21 | | 0.037 | | 5 / 5 |
| PHIL time course | Bacillota / Bacteroidota ratio | Wilcoxon rank sum | Ad | | 0.676 | | 5 / 5 |
| PHIL time course | 16S rRNA copies/mg | Wilcoxon rank sum | P7 | | 0.014 | | 6 / 4 |
| PHIL time course | 16S rRNA copies/mg | Wilcoxon rank sum | P14 | | 0.478 | | 8 / 6 |
| PHIL time course | 16S rRNA copies/mg | Wilcoxon rank sum | P21 | | 1.000 | | 5 / 5 |
| PHIL time course | 16S rRNA copies/mg | Wilcoxon rank sum | Ad | | 0.403 | | 5 / 5 |
| PHIL time course | Bacillota (%) | Wilcoxon rank sum | P1 | | 0.216 | | 3 / 4 |
| PHIL time course | Bacillota (%) | Wilcoxon rank sum | P7 | | 0.043 | | 6 / 4 |
| PHIL time course | Bacillota (%) | Wilcoxon rank sum | P14 | | 0.478 | | 8 / 6 |
| PHIL time course | Bacillota (%) | Wilcoxon rank sum | P21 | | 0.060 | | 5 / 5 |
| PHIL time course | Bacillota (%) | Wilcoxon rank sum | Ad | | 0.403 | | 5 / 5 |
| PHIL time course | Bacteroidota (%) | Wilcoxon rank sum | P1 | | 0.377 | | 3 / 4 |
| PHIL time course | Bacteroidota (%) | Wilcoxon rank sum | P7 | | 0.331 | | 6 / 4 |
| PHIL time course | Bacteroidota (%) | Wilcoxon rank sum | P14 | | 1.000 | | 8 / 6 |
| PHIL time course | Bacteroidota (%) | Wilcoxon rank sum | P21 | | 0.037 | | 5 / 5 |

| | | | | | | | | | | |
|---|---|---|---|---|---|---|---|---|---|---|
| PHIL time course | Bacteroidota (%) | Wilcoxon rank sum | Ad | | 0.676 | | | 5 / 5 | | |
| PHIL time course | Gammaproteobacteria (%) | Wilcoxon rank sum | P1 | | 0.112 | | | 3 / 4 | | |
| PHIL time course | Gammaproteobacteria (%) | Wilcoxon rank sum | P7 | | 0.043 | | | 6 / 4 | | |
| PHIL time course | Gammaproteobacteria (%) | Wilcoxon rank sum | P14 | | 0.272 | | | 8 / 6 | | |
| PHIL time course | Gammaproteobacteria (%) | Wilcoxon rank sum | P21 | | 0.095 | | | 5 / 5 | | |
| PHIL time course | Gammaproteobacteria (%) | Wilcoxon rank sum | Ad | | 0.403 | | | 5 / 5 | | |
| PHIL time course | Ligilactobacillus (%) | Wilcoxon rank sum | P1 | | 1.000 | | | 3 / 4 | | |
| PHIL time course | Ligilactobacillus (%) | Wilcoxon rank sum | P7 | | 0.014 | | | 6 / 4 | | |
| PHIL time course | Ligilactobacillus (%) | Wilcoxon rank sum | P14 | | 0.561 | | | 8 / 6 | | |
| PHIL time course | Ligilactobacillus (%) | Wilcoxon rank sum | P21 | | 0.590 | | | 5 / 5 | | |
| PHIL time course | Ligilactobacillus (%) | Wilcoxon rank sum | Ad | | 1.000 | | | 5 / 5 | | |
| **F. Transient depletion (dEosNeo vs WTNeo) at P14** | | | | | | | | | | |
| dEosNeo P14 | Bray-Curtis | PERMANOVA: ~ genotype | genotype | 2.63 | 0.048 | 0.208 | | 7 / 5 | | |
| dEosNeo P14 | Observed ASVs | Wilcoxon rank sum | genotype | | 0.028 | | | 7 / 5 | 49 / 73 | |
| dEosNeo P14 | Shannon | Wilcoxon rank sum | genotype | | 0.106 | | | 7 / 5 | 2.42 / 3.01 | |
| dEosNeo P14 | Simpson | Wilcoxon rank sum | genotype | | 0.639 | | | 7 / 5 | 0.853 / 0.885 | |
| dEosNeo P14 | Bacillota / Bacteroidota ratio | Wilcoxon rank sum | genotype | | 0.048 | | | 7 / 5 | 3.38 / 0.882 | |
| dEosNeo P14 | Ligilactobacillus ASV 62 (%) | ANCOM-BC2: ~ genotype | genotype | | | | 0.099 | 7 / 5 | 0.28 / 0 | |
| dEosNeo P14 | Ligilactobacillus ASV 218 (%) | ANCOM-BC2: ~ genotype | genotype | | | | 0.099 | 7 / 5 | 0.154 / 0 | |
| **G. Transient depletion (dEosNeo vs WTNeo), adult** | | | | | | | | | | |
| dEosNeo adult | Bray-Curtis | PERMANOVA: ~ genotype | genotype | 22.11 | 0.027 | 0.787 | | 3 / 5 | | |
| dEosNeo adult | Observed ASVs | Wilcoxon rank sum | genotype | | 0.036 | | | 3 / 5 | 205 / 45 | |
| dEosNeo adult | Shannon | Wilcoxon rank sum | genotype | | 0.036 | | | 3 / 5 | 4.16 / 2.99 | |
| dEosNeo adult | Simpson | Wilcoxon rank sum | genotype | | 0.036 | | | 3 / 5 | 0.973 / 0.933 | |
| dEosNeo adult | Bacillota / Bacteroidota ratio | Wilcoxon rank sum | genotype | | 0.036 | | | 3 / 5 | 0.825 / 0.387 | |
| dEosNeo adult | Bacillota (%) | Wilcoxon rank sum | genotype | | 0.037 | | | 3 / 5 | 42 / 26.2 | |
| dEosNeo adult | Bacteroidota (%) | Wilcoxon rank sum | genotype | | 0.136 | | | 3 / 5 | 50.9 / 62.5 | |
| dEosNeo adult | Pseudomonadota (%) | Wilcoxon rank sum | genotype | | 0.136 | | | 3 / 5 | 1.88 / 4.18 | |
| dEosNeo adult | Deferribacterota (%) | Wilcoxon rank sum | genotype | | 0.036 | | | 3 / 5 | 1.03 / 0.00182 | |
| **H. Eosinophil mCAT (dEosmCAT vs control) at P14** | | | | | | | | | | |
| dEosmCAT P14 | Bray-Curtis | PERMANOVA: ~ genotype | genotype | 1.38 | 0.208 | 0.059 | | 10 / 14 | | |
| dEosmCAT P14 | Observed ASVs | Wilcoxon rank sum | genotype | | 0.837 | | | 10 / 14 | 46.5 / 42 | |
| dEosmCAT P14 | Shannon | Wilcoxon rank sum | genotype | | 0.188 | | | 10 / 14 | 2.5 / 2.32 | |
| dEosmCAT P14 | Simpson | Wilcoxon rank sum | genotype | | 0.396 | | | 10 / 14 | 0.861 / 0.851 | |
| dEosmCAT P14 | Lachnospiraceae (ASF356), gen | ANCOM-BC2: ~ genotype | genotype | | | | 0.043 | 10 / 14 | 0.811 / 0.0635 | 1.06 / 0.786 |
| dEosmCAT P14 | Turicimonas, genus (%) | ANCOM-BC2: ~ genotype | genotype | | | | 0.043 | 10 / 14 | 1.29 / 0.237 | 1.83 / 0.561 |
| dEosmCAT P14 | Escherichia-Shigella, genus (%) | ANCOM-BC2: ~ genotype | genotype | | | | 0.051 | 10 / 14 | 0 / 0 | 0.0239 / 0.244 |
| dEosmCAT P14 | Desulfovibrio, genus (%) | ANCOM-BC2: ~ genotype | genotype | | | | 0.055 | 10 / 14 | 0 / 0.00783 | 0.223 / 0.431 |
| dEosmCAT P14 | Clostridioides, genus (%) | ANCOM-BC2: ~ genotype | genotype | | | | 0.058 | 10 / 14 | 0 / 0.309 | 0.388 / 1.11 |
